# DipM organizes cell division in the *Brucella abortus* pathogen

**DOI:** 10.64898/2026.12.18.775152

**Authors:** Audrey Verhaeghe, Augustin Marquilly, Katy Poncin, Erika Hendrickx, Francesco Buccheri, Marc Dieu, Linus Wilhelm, Patricia Renard, Dukas Jurėnas, Xavier De Bolle

**Affiliations:** Research Unit in Biology of Microorganisms (URBM), Narilis University of Namur (UNamur), Namur, Belgium; Biochemistry and Genetics of Microorganisms (BGM), Louvain Institute of Biomolecular Science and Technology (LIBST), UCLouvain (UCL), Louvain-la-Neuve, Belgium; Center for Microscopy and Molecular Imaging (CMMI), Université Libre de Bruxelles, Gosselies, Belgium; MaSUN, Mass Spectrometry Facility, University of Namur (UNamur), Namur, Belgium; Bacterial Genetics and Physiology, Faculté des Sciences, Belgium WEL Research Institute, Université Libre de Bruxelles (ULB), Wavre, Belgium

## Abstract

Bacterial cell division is a precisely controlled mechanism, involving the regulation of the activity and localization of enzymes cleaving or synthesizing peptidoglycan. While this molecular process has been detailed in model organisms, its regulation in bacterial pathogens remains mostly unknown. Here we characterize the essential DipM lipoprotein involved in cell division control in the *Brucella abortus* pathogen. While it is a crucial actor of cell division, DipM depletion does not generate filamentation but a spectacular bulge at midcell, due to a misorientation of envelope growth, generating localized swelling instead of constriction. Pulldown analysis and bacterial two-hybrid assays suggest that *B. abortus* DipM is able to contact lytic transglycosylases and the cell division complex FtsQLB. DipM is localized at the midcell thanks to two structural elements, a LysM domain and a conserved dipeptide (R35F36) close to the N-terminus of the mature protein. Localization of truncated DipM variants suggest that this dipeptide could play a similar role in *Agrobacterium tumefaciens*. These results suggest that DipM is a crucial cell division organizer in *B. abortus*.

## Introduction

Peptidoglycan (PG) is an essential component of the bacterial cell wall and plays a central role in maintaining cell shape and envelope integrity ^1–3^. During bacterial growth and division, the PG layer must be continuously remodeled through the coordinated action of synthetic and hydrolytic enzymes. This process requires tight spatial and temporal regulation to ensure that new cell wall material is inserted at the appropriate sites while preserving envelope integrity ^1,4–6^. Failure to properly coordinate PG synthesis and hydrolysis can result in severe morphological defects and loss of viability ^1,7–10^.

This regulation is particularly critical during cell division, when the existing cell wall must be remodeled at midcell to allow envelope invagination and the formation of two daughter cells ^1,3^. Cell constriction is driven by the divisome, a multiprotein complex coordinating PG synthesis, PG hydrolysis, and membrane invagination ^9^. Among the enzymes operating at the division site are amidases, endopeptidases, carboxypeptidases and lytic transglycosylases, whose activities must be carefully regulated to avoid uncontrolled cell wall degradation ^1,11–13^.

An important class of regulators involved in this process are proteins carrying a LytM domain ^1,14^. While some LytM proteins function as active metallopeptidases, others contain catalytically inactive or degenerated LytM (dLytM) domains that instead regulate the activity of PG hydrolases ^1^. In *Escherichia coli*, the dLytM proteins EnvC and NlpD activate the N-acetylmuramoyl-L-alanine amidases responsible for daughter-cell separation ^14^. EnvC associates with the divisome through the FtsEX complex and activates AmiA and AmiB, whereas NlpD is an outer membrane lipoprotein that activates AmiC ^9,15^. Structural studies revealed that dLytM proteins act primarily through protein-protein interactions, relieving autoinhibition of their cognate amidases and thereby stimulating PG hydrolysis at the division site ^16,17^. Both EnvC and NlpD localize at midcell, and simultaneous loss of these proteins results in profound defects in cell separation and rise of a chaining phenotype ^8,9^.

Homologs of dLytM-containing proteins can be found in other bacterial classes. While EnvC homologs are present across bacterial classes, NlpD homologs are restricted to beta-, gamma- and alphaproteobacteria ^1^. Homologs of NlpD present in alphaproteobacteria are known as DipM proteins. DipM homologs generally contain one or several LysM domains capable of binding peptidoglycan and are implicated in a broader range of cell division processes ^1,10,18,19^. In *Caulobacter crescentus*, DipM_Cc_ is a soluble periplasmic protein containing four LysM domains and one dLytM domain. DipM_cc_ localizes to the division site through its LysM domains ^10,18,19^, interacts with proteins involved in PG remodeling, including AmiC, FtsN, SdpA and SdpB ^17,19^ and contributes to the coordination of envelope remodeling during cytokinesis. Cells lacking DipM_Cc_ become filamentous and display defects in envelope architecture ^10,18,19^, including thickened peptidoglycan and increased intermembrane distance ^10^.

A distinct situation has been described in *Agrobacterium tumefaciens*, a unipolarly growing alphaproteobacterium ^20^. DipM_At_ is an essential outer membrane lipoprotein carrying two LysM domains and one dLytM domain ^1^. Unlike its counterpart in *C. crescentus*, DipM_At_ localizes both at the growing pole and at the division site ^1^. Depletion of DipM_At_ results in severe morphological abnormalities, including midcell bulging, ectopic pole formation and defects in polar growth termination. These observations suggested that DipM_At_ may not only regulate PG hydrolases but may also contribute to the spatial organization and stabilization of the division apparatus ^1^.

Despite the increasing understanding of DipM function in model alphaproteobacteria, little is known about its role in bacterial pathogens. The intracellular pathogen *Brucella abortus* belongs to the Hyphomicrobiales and shares a unipolar growth mode with *A. tumefaciens* ^21^. This class III pathogen encodes an essential DipM homolog that differs from previously characterized proteins by containing only a single LysM domain and a single dLytM domain. DipM_Ba_ is an outer membrane lipoprotein that localizes exclusively at the division site, and its depletion has been reported to cause swelling at midcell, suggesting defects in septal envelope remodeling ^22^. Previous ChIP-seq analysis proposed that the *dipM* gene was a target of CtrA, the master cell cycle regulator in *B. abortus* ^22,23^. The molecular basis of DipM recruitment to the division site, its interaction partners, and its precise role during cell division remain unknown.

Here, we characterize the essential cell division factor DipM in *B. abortus*. We show that DipM depletion disrupts septal constriction and alters peptidoglycan insertion, resulting in an unusual midcell swelling phenotype. We further identify interactions between DipM and proteins involved in cell division and cell wall remodeling, including the FtsQLB complex, AmiC and the lytic transglycosylase MltB. Finally, we demonstrate that DipM localization relies on two independent determinants, a LysM domain and a conserved N-terminal R35F36 motif, and provide evidence that this localization mechanism is conserved in alphaproteobacteria.

## Results

### DipM depletion disrupts cell constriction during cell division and alters peptidoglycan insertion

Given the essentiality of *dipM*, we constructed a *dipM* depletion strain using an anhydrotetracycline (AHTC)-inducible CRISPRi system. Depletion of *dipM* resulted in a striking morphological phenotype characterized by bulging at midcell, which became visible after 4 h of induction (Fig. 1A). The defect progressively intensified over time, with bacteria displaying pronounced swellings after 7 h 30 min of depletion. In addition, cells became elongated, suggesting that cell division was impaired. After 24 h of depletion, the characteristic short rod-shaped morphology of *B. abortus* was almost completely lost, and cells appeared bloated and enlarged, often displaying multiple poles and branching events. No morphological defect was observed in the absence of AHTC induction. These cellular abnormalities were accompanied by a clear growth defect in liquid culture (Fig. 1D).

**Fig. 1.**
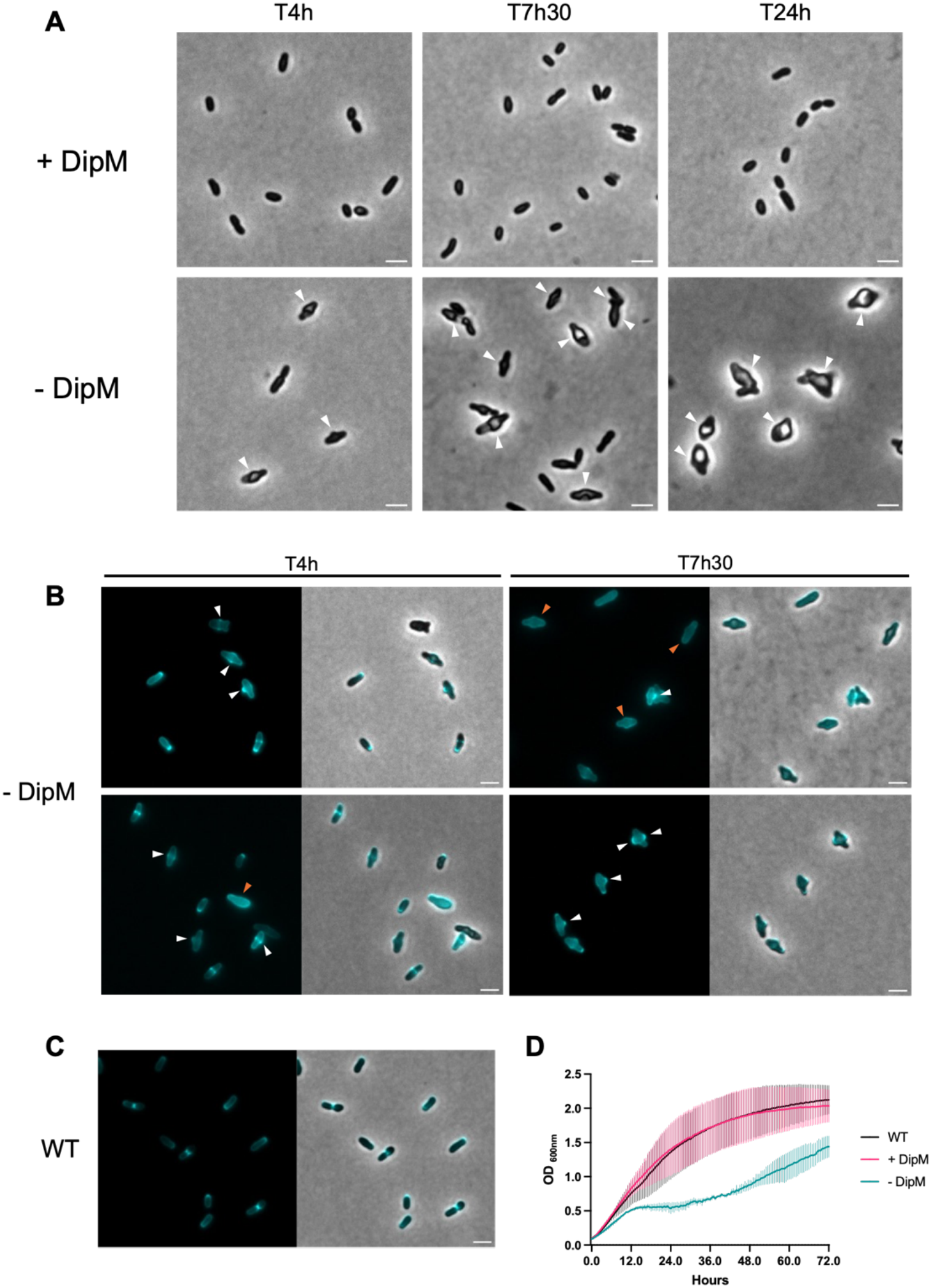
| DipM depletion leads to midcell bulging and ectopic pole formation in *B. abortus*. (A) Phase-contrast microscopy of the *dipM* depletion strain. Depletion is performed through the CRIPSRi method, induced by anhydrotetracycline (ATHC) addition at concentration 0.2 μg/mL (-DipM). No AHTC was added in the +DipM control. Microscopy was performed after 4 h, 7h30 and 24 h of depletion. The +DipM control showed a WT-like phenotype over the period of 24 h. The -DipM cells present morphology defects (white arrows) starting at T4h with the presence of bulging at midcell. Defects are accentuated at T7h30 with a majority of cells presenting bulges at midcell. At T24h, cells are rounded, present ectopic poles and strong morphology defects. (B+C) Short-pulse HADA labeling was performed in the (B) depletion strain -DipM at T4h and T7h30 and the (C) WT to identify new PG synthesis and recycling. The labeling allowed to distinguish between two phenotypes. First, some cells present excessive accumulation of HADA signal at midcell (white arrows). Labeling in the WT allows to identify the localization of the septum with constriction of the cell. The depletion strain does not present HADA labeling indicating presence of a constriction site. Moreover, other cells display a homogenous HADA signal all around the cell (orange arrows), indicating perturation of the membrane synthesis. Scale bar: 2 μm. (D) Growth in liquid culture indicate a growth defect during *dipM* depletion (-DipM; teal), compared to the WT (black) or when the depletion is not induced (+ DipM; magenta).

To investigate whether these defects were associated with altered peptidoglycan synthesis, cells were labelled with the fluorescent D-amino acid HADA during DipM depletion. In wild-type cells, HADA incorporation was predominantly observed at the division site, where active constriction was taking place (Fig. 1C). In contrast, DipM-depleted cells accumulated newly synthesized peptidoglycan at midcell without the formation of a visible constriction (Fig. 1B). Furthermore, some cells displayed a diffuse HADA signal distributed around the cell envelope rather than being restricted to specific growth sites. These observations suggest that depletion of DipM disrupts the spatial organization of peptidoglycan insertion, at least during division.

Since the HADA labelling indicated a strong defect in septal peptidoglycan remodelling, we sought to further characterize the associated morphological abnormalities using scanning electron microscopy (SEM) and transmission electron microscopy (TEM). SEM analysis confirmed the appearance of midcell bulges after 4 h of depletion (Fig. 2A). These swellings became larger and more numerous over time, with branching and ectopic pole formation becoming increasingly apparent after prolonged depletion. At 24 h, cells had lost their typical rod shape and displayed severe swelling and envelope abnormalities.

**Fig. 2.**
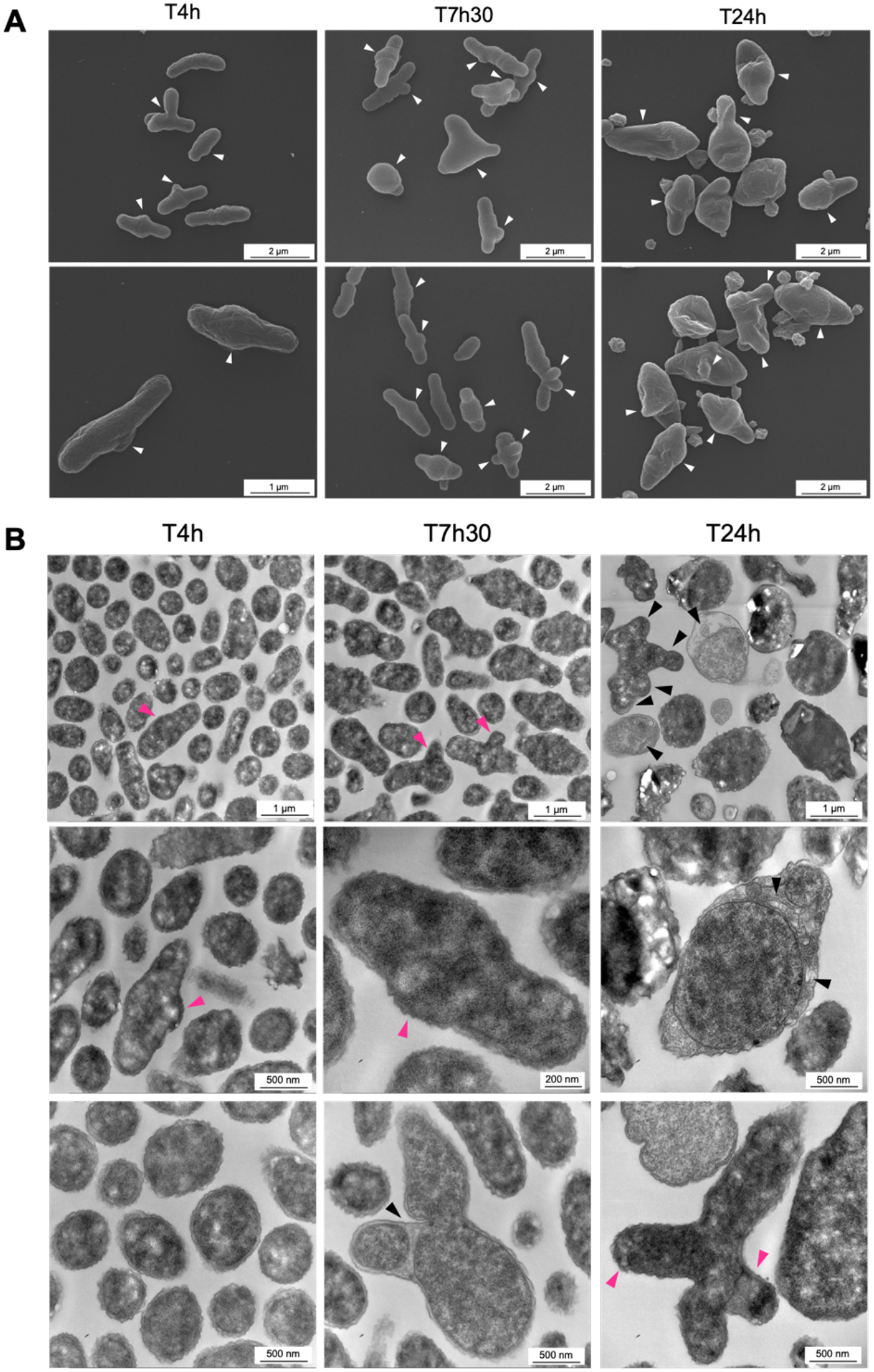
| SEM and TEM analysis indicate the formation of ectopic poles and absence of septum formation during *dipM* depletion. (A) SEM imaging was performed during *dipM* depletion at T4h, T7h30 and T24h. White arrows indicate morphology defects starting at T4h, increasing in intensity at T7h30. Images at T24h indicated to formation of big gulfed cells, loosing the rod-shape. (B) TEM imaging was performed during *dipM* depletion at T4h, T7h30 and T24h. Images indicate absence of constriction, but rather new growth at midcell, as well as formation of new poles at the midcell (magenta arrows). No enlargment of the periplasm was observed. At T24h, strong disruption of the division is observed giving rise in uncontroled growth of the cells with multiple poles or membrane accumulation (black arrows) in the periplasm. Scale bars are indicated on images.

TEM analysis revealed that bulging was not associated with enlargement of the periplasmic space at the division site (Fig. 2B). Instead, new envelope material appeared to accumulate at sites corresponding to future division planes, but with an envelope similar to the wild-type strain. This abnormal envelope synthesis frequently resulted in the formation of ectopic poles and localized enlargements of the cell body. At 24 hours of depletion, cells displayed extensive envelope perturbations, including accumulation of cell wall material, multiple poles and aberrant membrane structures within the periplasm. Taken together, these observations indicate that DipM is required for proper septal constriction and for controlling orientation of envelope growth during cell division.

### DipM associates with divisome components and peptidoglycan-remodelling enzymes

To gain insight into the molecular function of DipM, we investigated its interaction network by performing a pull-down assay using a strain expressing DipM-mNeonGreen from its native chromosomal locus. Protein complexes were recovered using anti-mNeonGreen affinity beads and subsequently identified by mass spectrometry. A subset of highly enriched proteins is presented in Table 1.

**Table 1.** | DipM might interact with actors of the divisome complex, such as the FtsQLB complex and autolysins. Pulldown assay and Mass Spectrometry was performed on DipM-mNG and compared to the WT. Read amounts of three replicates was used to determine the mean (column DipM and WT), before calculating the DipM/WT ratio. This table holds the candidates with the highest ratios and a (at least partial) periplasmic localization. The D,D-carboxypeptidase encoded by BAB1_2037 was annotated as “low fitness” in Tn-seq data generated on rich medium with *B. abortus* 2308 ^22,24^. Results including cytoplasmic hits can be found in *Table S1.* *As this protein has not been annotaed in *B. abortus,* accession number in *B. melitensis* was employed.

| **Identified Proteins** | **Accession Number** | **Alternate ID** | **Localization** | **Molecular Weight** | **DipM** | **WT** | **(DipM+1)/ (WT+1)** | **log<sub>2</sub>(DipM+1)-log(WT+1)** |
|---|---|---|---|---|---|---|---|---|
| **mNeonGreen** | QKaty23 | mNG |  | 27 kDa | 566.0 | 0.66 | **340.2** | **8.4** |
| Cell divison protein FtsB | Q2YPV2 | **FtsB** | periplasmic / cytoplasmic membrane | 13 kDa | 18.0 | 0 | **19.0** | **4.2** |
| Peptidoglycan-binding LysM:Peptidase M23/M37 | Q2YNM3 | **DipM** | lipoprotein | 44 kDa | 839.33 | 53.66 | **15.4** | **3.9** |
| Secretion protein HlyD | Q2YRG6 | HlyD | periplasmic / cytoplasmic membrane | 44 kDa | 24.33 | 0.66 | **15.2** | **3.9** |
| Soluble lytic murein transglycosylase (Slt) | Q8YG59* | **SdpA** | periplasmic / cytoplasmic membrane | 75 kDa | 12.66 | 0 | **13.7** | **3.8** |
| Cell division protein FtsQ | Q2YLY9 | **FtsQ** | periplasmic / cytoplasmic membrane | 32 kDa | 45.33 | 3.0 | **11.6** | **3.5** |
| Cell division ATP-binding protein FtsE | Q2YR72 | FtsE | periplasmic / cytoplasmic membrane | 25 kDa | 21.33 | 1.33 | **9,.6** | **3.3** |
| D-alanyl-D-alanine carboxypeptidase 1, S11 family | Q2YR35 | BAB1_2037 | periplasmic / cytoplasmic membrane | 40 kDa | 6.33 | 0 | **7.3** | **2.9** |
| Cell division protein FtsL | Q2YM64 | **FtsL** | periplasmic / cytoplasmic membrane | 15 kDa | 18.33 | 1.66 | **7.3** | **2.9** |
| Transporter, putative HylD fusion domain | Q2YPC9 |  | cytoplasmic membrane | 41 kDa | 14.0 | 1.66 | 5.6 | 2.5 |
| AsmA-like | Q2YRB2 |  | periplasmic / cytoplasmic membrane | 69 kDa | 22.33 | 3.33 | 5.4 | 2.4 |
| L,D-transpeptidase Ldt2 | Q2YNZ6 |  | lipoprotein | 23 kDa | 4.33 | 0 | 5.3 | 2.4 |
| Glycosyl-transferase (GT) & D,D-transpeptidase (TP) | Q2YNY5 | **Pbp1-like** | periplasmic / cytoplasmic membrane | 83 kDa | 34.33 | 5.66 | 5.3 | 2.4 |
| Transmembrane D,D-TP | Q2YM65 | FtsI | periplasmic / cytoplasmic membrane | 66 kDa | 23.0 | 4.0 | 4.8 | 2.3 |
| N-acetylmuramoyl-L-alanine amidase | Q2YNN6 | **AmiC** | periplasmic | 47 kDa | 23.33 | 4.33 | 4.6 | 2.2 |
| Transmembrane GT | Q2YM70 | FtsW | periplasmic / cytoplasmic membrane | 42 kDa | 9.33 | 1.33 | 4.4 | 2.1 |
| Outer membrane efflux protein | Q2YNS2 | TolC | outer membrane / periplasmic | 48 kDa | 12.66 | 3.66 | 2.9 | 1.6 |
| D-alanyl-D-alanine carboxypeptidase 1, S11 family | Q2YRJ2 | BAB1_1193 | periplasmic / cytoplasmic membrane | 50 kDa | 4.33 | 2.33 | 1.6 | 0.7 |

Among the proteins identified were several factors involved in septal peptidoglycan remodelling, including the autolysins AmiC and SdpA, as well as a D,D-carboxypeptidase, predicted to be functional in rich medium ^22,24^. Interestingly, these results resemble previous observations obtained for DipM homologues in *C. crescentus*, suggesting conserved functions among alphaproteobacteria ^17^. In addition, proteins belonging to the divisome complex were identified. Although DipM was previously shown to interact with FtsN in *C. crescentus* ^17,19^, no clear FtsN homologue can be predicted in the *B. abortus* genome. Instead, proteins corresponding to the FtsQLB complex^25^, namely FtsQ, FtsL and FtsB, were significantly enriched in the pull-down experiment (Table 1). To further investigate this observation, FtsB was fused to mNeonGreen (mNG) at its chromosomal locus and examined by fluorescence microscopy. FtsB localized predominantly at midcell in dividing bacteria (Fig. 3), consistent with its predicted role as a divisome component.

**Fig. 3.**
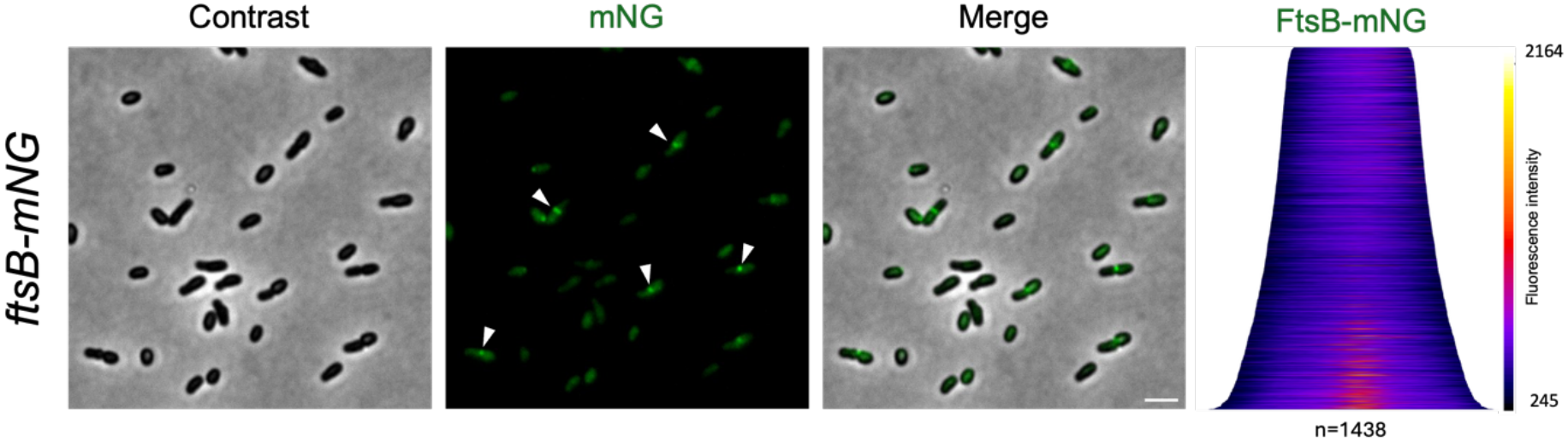
| FtsB localizes at the septum in *B. abortus*. *ftsB* was fused to a copy of mNG at the locus. Localized signal was identified at the septum of dividing cells (arrows). The right panels show demographic representations of mNG localization. Cells are aligned based on their length (smallest on top). The graph corresponds to one representative experiment with 1438 bacteria. Scale bar: 2 μm

Because DipM depletion results in severe defects in cell division, we investigated whether the localization of FtsB was affected under these conditions. To this end, CRISPRi-mediated depletion of *dipM* was induced in the FtsB-mNG background. Whereas non-induced cells displayed a discrete septal FtsB focus, dipM-depleted cells frequently exhibited two distinct fluorescent foci flanking the swollen midcell region (Fig. 4). In other cells, FtsB-mNG appeared dispersed along the cell envelope. Interestingly, the appearance of two FtsB-mNG foci corresponded closely to the position of HADA incorporation observed on either side of the bulging region during DipM depletion (Fig. 1B). These observations suggest that loss of DipM either directly or indirectly affects divisome organization during constriction.

**Fig. 4.**
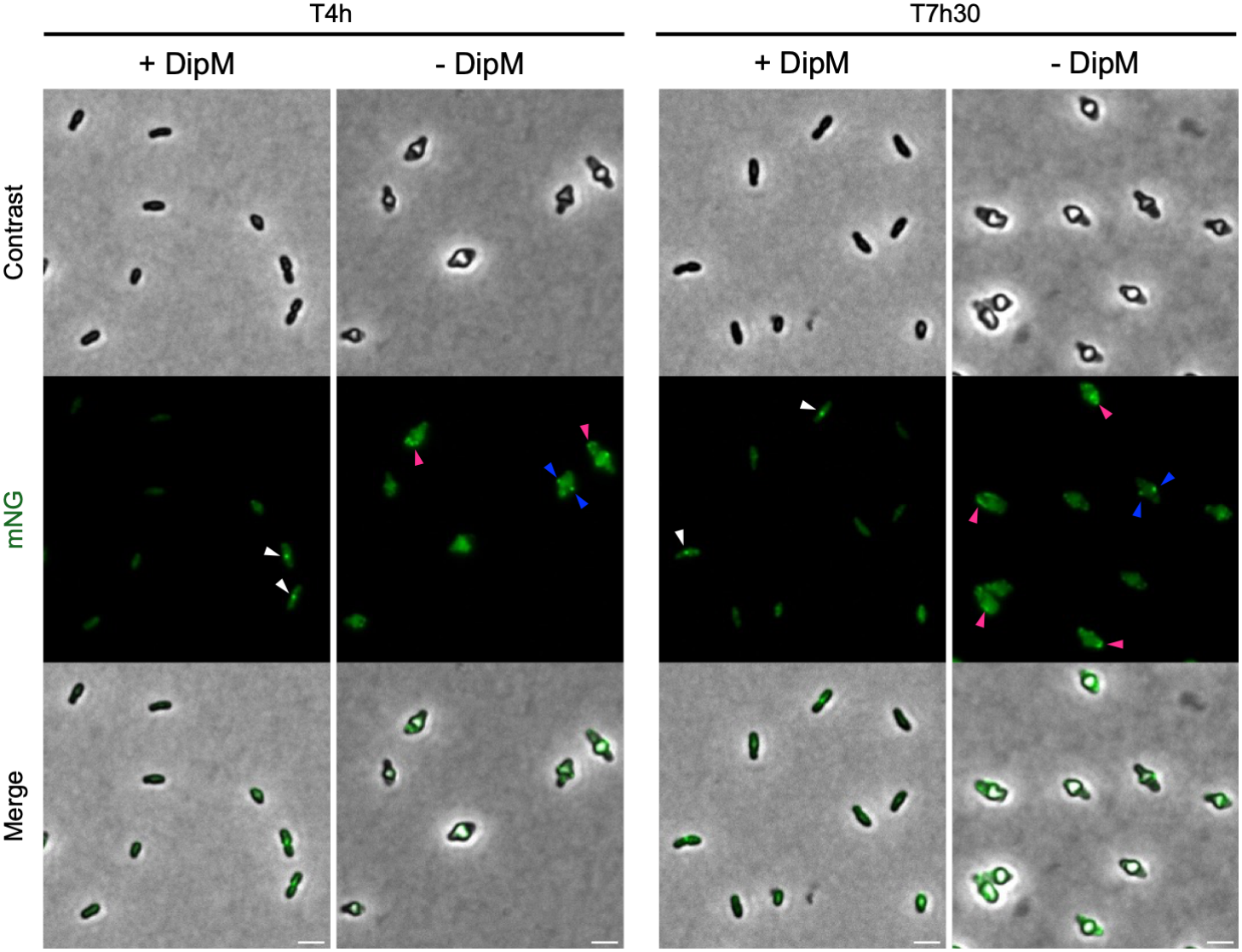
| FtsB-mNG localization is perturbed during *dipM* depletion. FtsB localization was assessed during *dipM* depletion (-DipM) at T4h and T7h30. FtsB localized at the septum / constriction site (white arrows) in the control condition when depletion was not induced (+DipM). During depletion, foci of FtsB-mNG localized at the midcell on the outer region (blue arrows) of the observed bulges. FtsB-mNG signal could also be observed at ectopic sites at a pole or another region of the cell which was not the septum (magenta arrows). These results indicate that depleting *dipM* disrupts FtsB-mNG localization. Scale bar: 2 μm.

Since no obvious interaction partner located close to the outer membrane could be identified through the pull-down experiment, we complemented our analysis using an AlphaFold-based interaction prediction approach adapted from the AF-pool strategy described by Todor *et al.* ^26^. Screening of the *B. abortus* extracytoplasmic proteome identified the lytic transglycosylase MltB as a potential interaction partner (Fig. S1A). Structural predictions suggested that the interaction involved the N-terminal region of DipM (Fig. S1B-D).

Putative interactions identified through the pull-down and AlphaFold analyses were subsequently tested using a bacterial two-hybrid assay adapted to the periplasmic environment ^27,28^. Positive interactions were detected between DipM and AmiC, as well as between DipM and MltB (Fig. 5A). A weaker but reproducible interaction was also observed between DipM and FtsB. In addition, DipM was able to self-interact, and MltB showed also evidence of self-association. Quantification through β-galactosidase assays further supported interactions between DipM and AmiC, MltB and FtsB (Fig. 5B). Together, these data place DipM within a network composed of divisome proteins and peptidoglycan-remodelling enzymes, supporting a role as a coordinator of septal envelope remodelling.

**Fig. 5.**
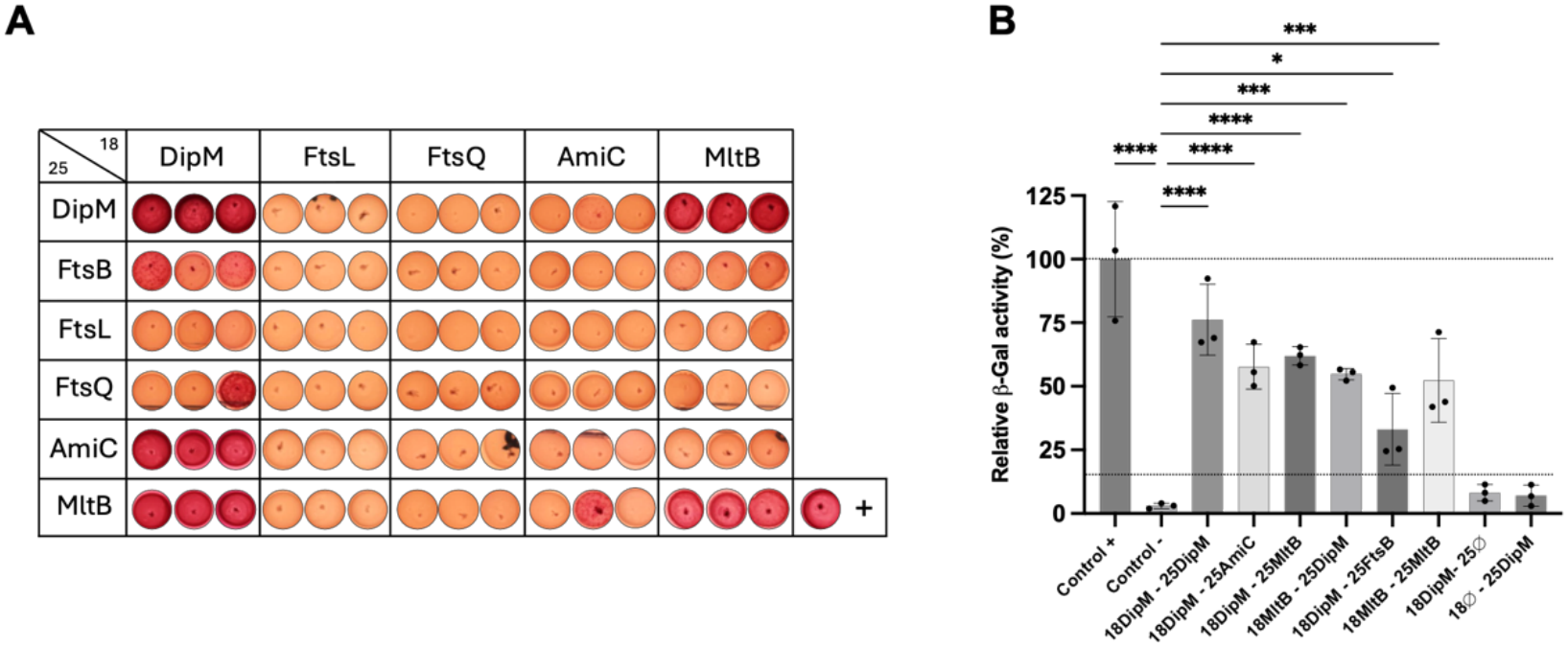
| DipM interacts with AmiC, FtsB and MltB. (A) Bacterial Adenylate Cyclase-Based Two-Hybrid (BACTH) assay adapted to the periplasmic environment was performed as described in Moura *et al.* ^28^. Genes of interest were inserted in the respective plasmids pUTM18C and pSTM25. Co-transformation was performed. Spots of three distinct clones were plated on MacConkey agar plates complemented with 1% maltose. The positive control presents red colonies. Similarly co-transformant holding DipM and MltB presented strong coloration. Co-transformants holding pUTM18C-DipM and pSTM25-AmiC presented strong coloration; pUTM18C-DipM and pSTM25-FtsB presented intermediate coloration. The opposite co-transformants with pUTM18C-AmiC/pUTM18C-FtsB and pSTM25-DipM did not present any coloration. Co-transformants holding pUTM18C-DipM and pSTM25-FtsQ showed colonies with and without red coloration. Similar observation was also established for pUTM18C-AmiC with pSTM25-MltB. Positive interaction was established between MltB-MltB and DipM-DipM. (B) β-Galactosidase assay on strains of interest. Relative activity was assessed, with the positive control ^28^ converted to 100% and the negative control to 3%. Signal >5 times negative control is interpreted as positive interaction (dashed lower line at 15%). Results indicate positive interaction between DipM and AmiC, DipM and MltB, DipM and FtsB. Statistical analysis was carried out by a one-way ANOVA (multiple comparisons) on Graphpad Prism (\**P*<0.05; \*\**P* <0.01; \*\*\**P* <0.001; \*\*\*\**P* <0.0001).

### DipM localizes to the division site through two independent localization determinants

DipM was previously shown to localize at the division site when fused to mNeonGreen (mNG) at its native chromosomal locus. To determine the molecular basis for this localization, a series of truncated DipM variants fused to mNG were expressed from the low-copy plasmid pMR10 and analysed by fluorescence microscopy (Fig. 6).

**Fig. 6.**
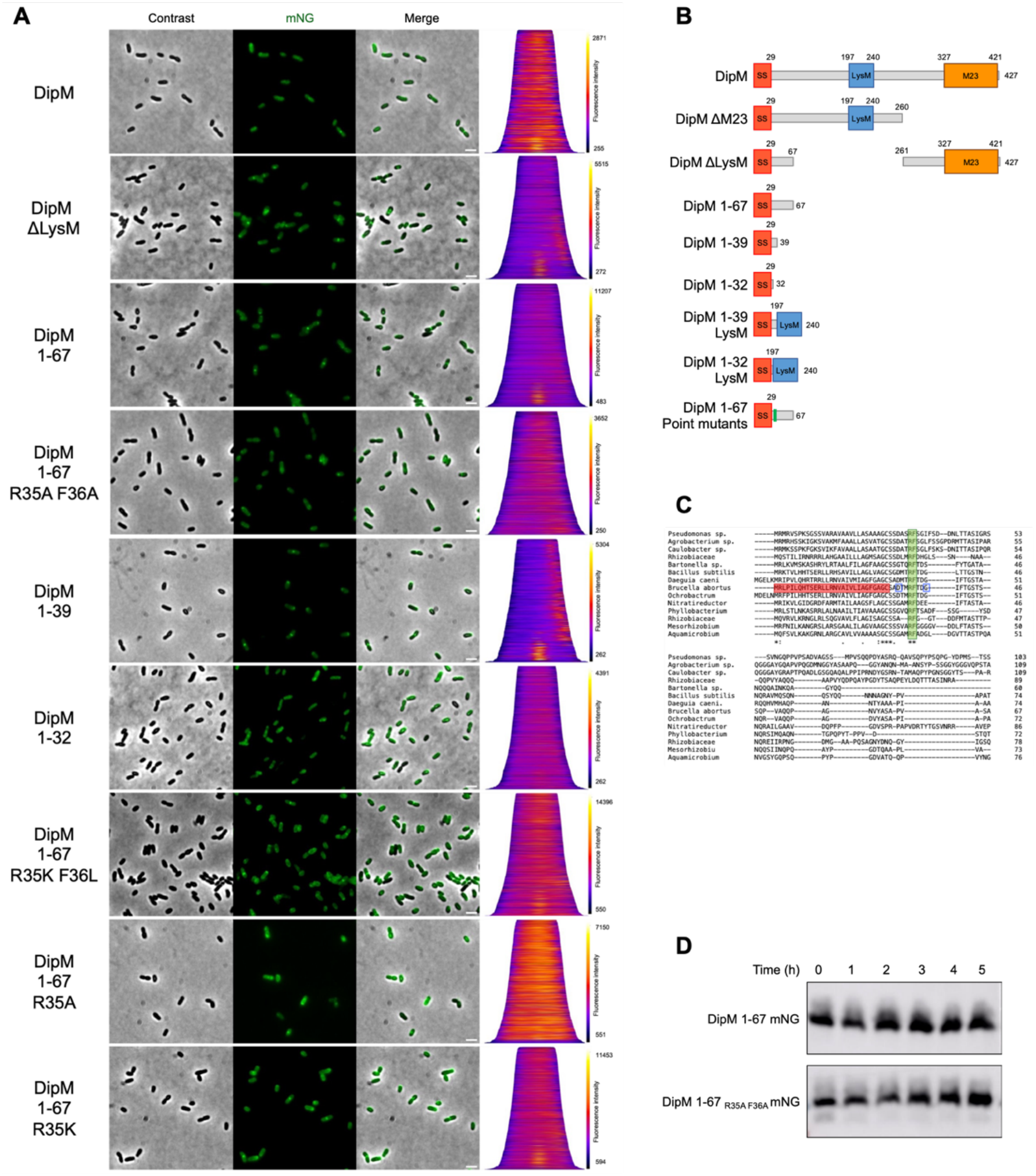
| DipM midcell localization in *B. abortus* is independent of the LysM domain; the presence of the two amino acids R35 and F36 are sufficient for localization. (A+B) Localization of truncated versions of *dipM* was established by fluorescence microscopy. Schematic representation of the *dipM* truncations with the lipoprotein signal (red), the LysM domain (blue) and the M23 pepidase / dLytM domain (orange). (A) DipM truncations, fused on the C-terminal to a copy of mNG, were placed on pMR10 replicative plasmids. The full-length protein localizes at midcell of dividing cells. Localization was maintained in a protein lacking the LysM domain (DipM ΔLysM), as well as a truncated version lacking LysM and M23 domains (DipM 1-67). Mutations or absence of the amino acids R35 and F36 led to loss of midcell localization. The right panels show demographic representations of mNG localization. Cells are aligned based on their length (smallest on top; old pole on the left). The graphs correspond to one representative experiment (number of bacteria: DipM n=380, DipM ΔLysM n=922, DipM 1-67 n=1275, DipM 1-67 _R35A F36A_ n=1007, DipM 1-39 n=372, DipM 1-32 n=1183, DipM 1-67 _R35K F36L_ n=1264, DipM 1-67 _R35A_ n=542, DipM 1-67 _R35K_ n=1169). Scale bar: 2 μm (C) Sequence alignment of DipM and homologues (N-terminus region). Two residues are conserved in the various homologues: R35 and F36 (green). Residue 32 and 39 are encircled in blue. Lipoprotein signal is represented in red. (D) Stability over a time-period of 5h was monitored for DipM_1-67_ and DipM_1-67 R35A F35A_ to determine potential instability due to the point mutations. Bacteria in liquid culture were treated with the bacteriostatic antibiotic chloramphenicol. Bacterial samples were taken at time-point 0h, 1h, 2h, 3h, 4h and 5h. Western blot analysis was performed with an anti-mNG antibody. For the two strains, no reduction in signal was observed.

The full-length DipM fusion displayed the expected septal localization (Fig. 6A). A schematic representation of the various truncations is shown in Fig. 6B. The protein contains an N-terminal lipoprotein signal sequence, a central LysM domain and a C-terminal degenerated M23 (dLytM) domain, separated by predicted disordered regions. Based on previous work in *C. crescentus* ^10,18,19^, the LysM domain was expected to be essential for DipM localization. Surprisingly, a variant lacking the LysM domain (DipM ΔLysM) retained clear midcell localization in *B. abortus* (Fig. 6A). Likewise, deletion of the dLytM domain (DipM ΔM23) did not impair recruitment to the division site (Fig. S2). These observations suggested that an additional localization determinant might be present elsewhere in the protein.

To identify such a determinant, we generated a truncated construct comprising only the first 67 amino acids of DipM. Unexpectedly, DipM 1-67 remained capable of localizing at midcell despite lacking both the LysM and dLytM domains (Fig. 6A). Sequence alignment of DipM homologues revealed strong conservation within the catalytic and LysM domains (Fig. S3), but also identified two highly conserved residues within the N-terminal region: arginine 35 (R35) and phenylalanine 36 (F36) (Fig. 6C). These residues are conserved in diverse alphaproteobacteria, including *A. tumefaciens*, and are even found in more distantly related species such as *Bacillus subtilis*.

Mutational analysis demonstrated the importance of these residues for localization. Simultaneous replacement of R35 and F36 by alanines completely abolished localization of the DipM 1-67 construct, whereas replacement by similar residues (R35K F36L) preserved septal localization (Fig. 6A). Additional truncation analysis further supported this conclusion. A construct containing the conserved dipeptide (DipM 1-39) localized efficiently at midcell, whereas a shorter construct lacking these residues (DipM 1-32) failed to localize.

Further mutational analyses revealed an unequal contribution of the two residues. Mutation of R35 alone resulted in loss of localization, whereas substitution of F36 by alanine retained septal recruitment (Fig. S2). Likewise, conservative substitutions of either residue preserved localization. Together, these observations indicate that R35 makes the major contribution to localization, while F36 likely plays a supportive role.

Because the two conserved residues are located immediately downstream of the predicted lipobox, we evaluated whether the mutations affected protein stability. Following chloramphenicol treatment, DipM 1-67 and DipM 1-67_R35A F36A_ remained detectable for at least 5 h and displayed comparable stability profiles (Fig. 6D), indicating that the localization defect was not caused by enhanced protein degradation. Correct production of all fusion proteins was additionally confirmed by Western blot analysis (Fig. S4).

Interestingly, constructs containing the LysM domain localized irrespective of the presence or absence of the R35F36 motif and frequently displayed localization at both the division site and the growing pole (Fig. S2). Similar polar localization was also observed for DipM 1-39. Taken together, these results indicate that DipM possesses two independent mechanisms capable of directing septal localization: one mediated by the LysM domain and a second mediated by the conserved R35F36 motif.

To investigate the possible role of MltB in DipM localization, a Δ*mltB* mutant was constructed and transformed with plasmids expressing the various DipM truncations. Localization patterns were largely maintained in the mutant background (Fig. S5). However, several constructs, particularly DipM 1-67 and DipM 1-67_R35K F36L_, appeared more diffuse in the absence of MltB. Although these observations do not support an essential role for MltB in DipM recruitment, they suggest that MltB may influence DipM accumulation at the division site. Given that the *C. crescentus* DipM homologue was proposed to regulate lytic transglycosylases, it is also possible that DipM acts upstream of MltB by recruiting or stimulating its activity during division.

### The R35F36-based localization mechanism in other alphaproteobacteria

Given the remarkable conservation of the R35F36 motif, we investigated whether the localization mechanism identified in *B. abortus* was conserved in other alphaproteobacteria.

The various DipM_Ba_ constructs were first introduced into *Agrobacterium tumefaciens*, whose endogenous DipM homologue localizes at both the growing pole and the division site ^1^. Full-length DipM_Ba_ localized to midcell and also displayed occasional polar accumulation (Fig. 7). Importantly, the minimal DipM 1-67 construct retained clear septal localization despite lacking both the LysM and dLytM domains. As observed in *B. abortus*, alanine substitutions of R35 and F36 abolished localization, whereas conservative substitutions preserved recruitment to the division site. Likewise, DipM 1-39 localized efficiently whereas DipM 1-32 did not. Notably, DipM 1-39 exhibited localization patterns remarkably similar to those reported for the endogenous *A. tumefaciens* protein, accumulating at both the growing pole and the septum ^1^. These observations suggest that the R35F36-dependent localization mechanism is conserved between *B. abortus* and *A. tumefaciens*.

**Fig. 7.**
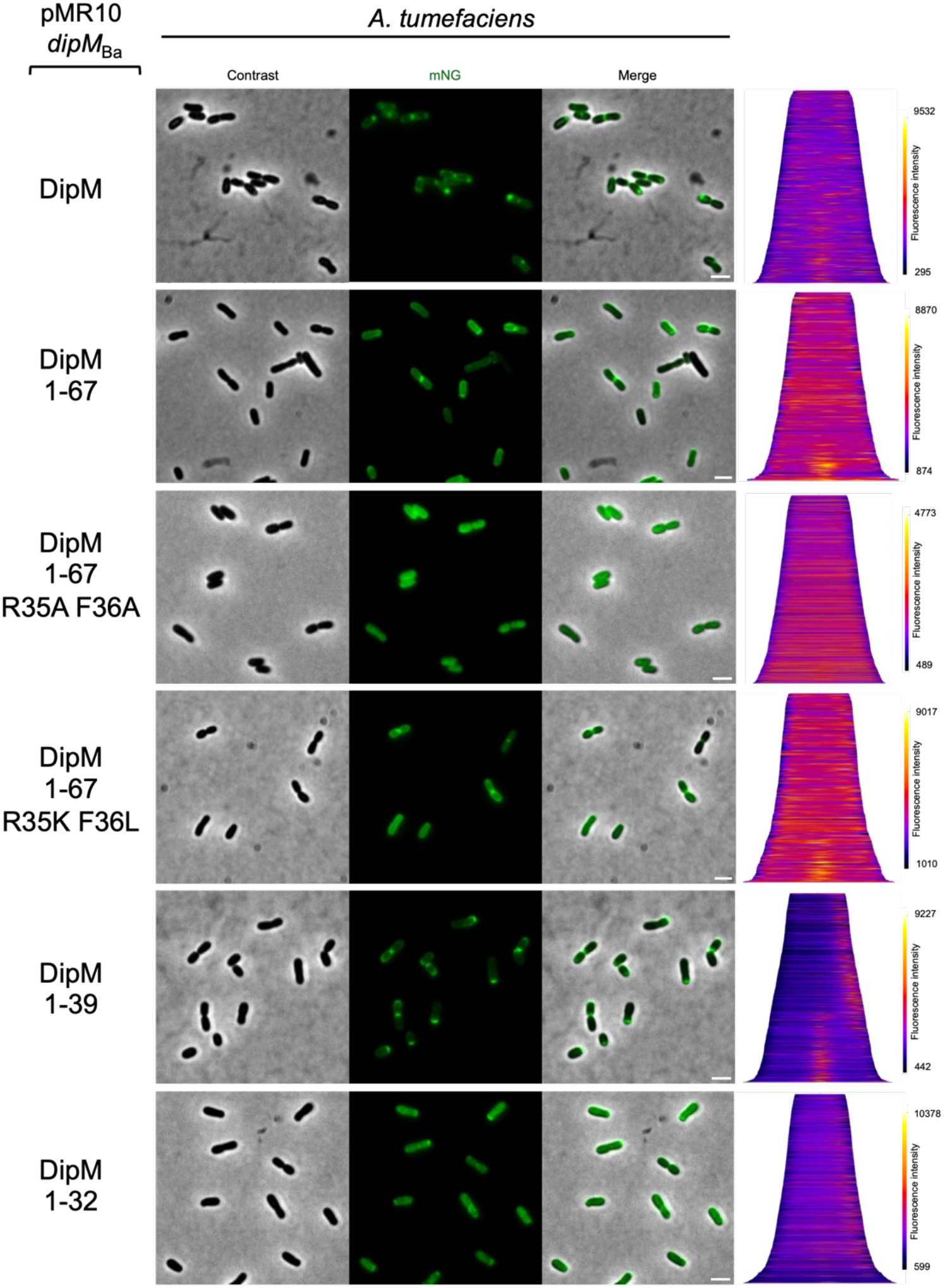
| DipM_Ba_ localizes midcell in *A. tumefaciens* and is dependent of the presence of the two amino acids R35 and F36. (A) Localization of truncated versions of *dipM* from *B. abortus* was established by fluorescence microscopy in *A. tumefaciens*. DipM_Ba_ truncations, fused on the C-terminal to a copy of mNG, were placed on pMR10 replicative plasmids. The full-length protein localizes at midcell of predivisional cells. Localization was maintained in a truncated version lacking any of the two predicted domains (DipM 1-67). Mutation or absence of the amino acids R35 and F36 lead to loss of midcell localization. The right panels show demographic representations of mNG localization. Cells are aligned based on their length (smallest on top; old pole on the left). The graphs correspond to one representative experiment (number of bacteria: DipM n=717, DipM 1-67 n=313, DipM 1-67 _R35A F36A_ n=1064, DipM 1-67 _R35K F36L_ n=347, DipM 1-39 n=923, DipM 1-32 n=1152). Scale bar: 2 μm

We next investigated DipM_Ba_ localization and functionality in *C. crescentus*. Expression of full-length DipM_Ba_ in wild-type *C. crescentus* resulted in largely diffuse fluorescence throughout the cell envelope (Fig. 8A). To determine whether the protein nevertheless retained functionality, a Δ*dipM* mutant was constructed. As previously reported, loss of DipM_Cc_ resulted in a filamentous phenotype (Fig. 8B) ^10,18,19^. Heterologous expression of DipM_Ba_ restored a non-filamentous morphology, indicating partial functional complementation (Fig. 8C). Nevertheless, cells exhibited elongated stalks and displayed reduced growth compared with the wild-type (Fig. 8D), suggesting incomplete replacement of the endogenous protein.

**Fig. 8.**
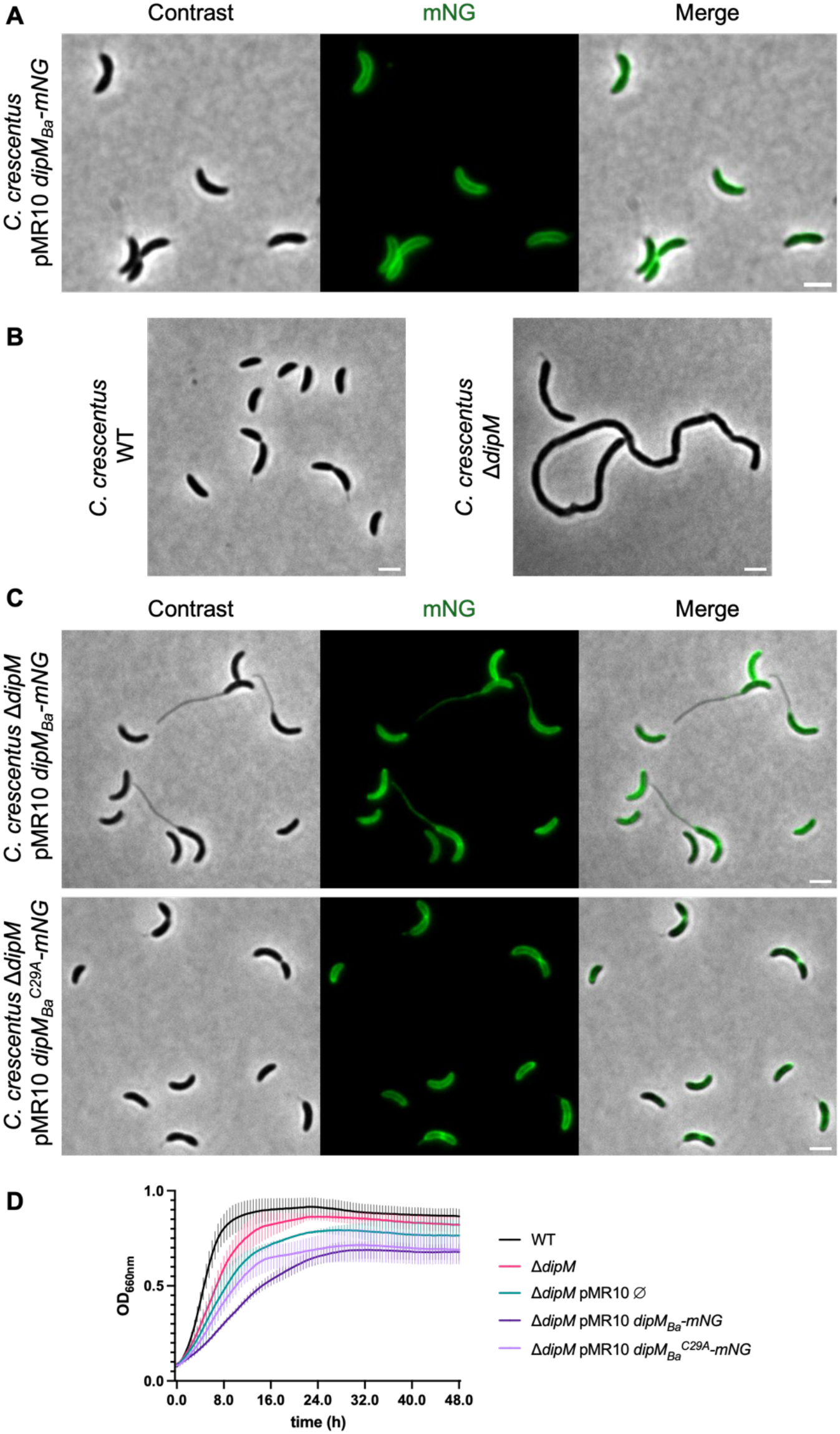
| DipM_Ba_ localizes midcell in *C. crescentus* when mutated to a soluble periplasmic protein, but the non-mutated DipM_Ba_ does not. (A) Localization of DipM from *B. abortus* was established by fluorescence microscopy in *C. crescentus*. The full-length protein localizes all around the cells. (B) A Δ*dipM* mutant was obtained in *C. crescentus,* depicting a filamentous phenotype. (C) Localization of DipM from *B. abortus* was established by fluorescence microscopy in the Δ*dipM* mutant in *C. crescentus.* This heterocomplementation resolved the filamentous phenotype observed in Δ*dipM,* but cells presented an elongated stalk. A point mutation of the cysteine C29A of *dipM*_Ba,_ fused to the mNG, was performed in a pMR10 and incorporated in Δ*dipM*. The heterocomplementation with the soluble DipM_Ba_ resulted in a WT-like phenotype, as well as an increased mNG signal at the septum. Scale bar: 2 μm. (D) The growth profile of the *C. cresenctus* strains was established in liquid. The presence of a pMR10 resulted in decreased growth. The point mutation C29A led to an increased growth compared to the unmutated *dipM*.

Because DipM_Cc_ is predicted to function as a soluble periplasmic protein, whereas DipM_Ba_ is an outer membrane lipoprotein, we hypothesized that differences in localization might limit complementation. A soluble DipM_Ba_ variant was therefore generated through mutation of the conserved lipobox cysteine (C29A). Expression of this variant restored a nearly wild-type morphology and resulted in detectable accumulation at division sites while maintaining diffuse periplasmic localization (Fig. 8C). Although growth remained slower than wild-type, these observations indicate that DipM_Ba_ can functionally replace DipM_Cc_ when appropriately positioned within the periplasm.

Finally, DipM_Ba_ was expressed in *Escherichia coli*, both in a wild-type background and in a Δ*nlpD* mutant, obtained through the Keio collection ^29^. In contrast to the observations made in alphaproteobacteria, DipM_Ba_ displayed uniform envelope localization without discernible septal accumulation (Fig. S6). Consistent with this observation, sequence comparisons revealed conservation of the R35F36 motif in *B. abortus*, *A. tumefaciens* and *C. crescentus*, but not in *E. coli* NlpD homologues (Fig. S7). Together, these results support the existence of an alphaproteobacteria-specific localization mechanism mediated by the conserved R35F36 motif.

## Discussion

### DipM is essential for cell division and peptidoglycan homeostasis in *Brucella abortus*

DipM belongs to the LytM regulator family, a group of proteins involved in peptidoglycan (PG) remodeling. It was first characterized in *C. crescentus*, where it acts as a scaffold coordinating autolytic activity with late divisome assembly during cell division ^17^. Similar to its *E. coli* homolog NlpD ^9^, DipM is non-essential in *C. crescentus*, although deletion of *dipM* causes pronounced cell division defects and altered cell morphology ^10,18,19^. In contrast, previous studies suggested that *dipM* is essential in *B. abortus* ^22,24^.

To investigate the role of DipM in *B. abortus*, we used an AHTC-inducible CRISPRi system to repress *dipM* expression in *B. abortus*. DipM depletion caused growth arrest (Fig. 1D) and progressive morphological defects (Fig. 1A), demonstrating that DipM is essential for viability under in vitro conditions. Interestingly, the DipM homolog of the closely related Hyphomicrobiale *A. tumefaciens* has also been reported to be essential ^1,21^, suggesting that DipM may have acquired a more critical function in polarly growing Alphaproteobacteria than in model organisms such as *C. crescentus*. Consistent with this possibility, DipM depletion produces markedly different morphological consequences in these organisms. Whereas depletion in *C. crescentus* primarily results in filamentation ^10,18,19^, depletion in both *A. tumefaciens* and *B. abortus* causes severe morphological abnormalities, including midcell bulging, inhibition of division, and formation of ectopic pole-like structures (Fig. 1) ^1^. These differences may reflect their distinct growth modes. Unlike *C. crescentus*, members of the Hyphomicrobiales lack a canonical elongasome and rely on polar growth, making them potentially more sensitive to perturbations in PG remodeling ^21^. Previous work in *C. crescentus* showed that DipM depletion alters PG architecture, resulting in thickened sacculi and widening of the division site due to accumulation of newly synthesized PG strands ^10^, which highlights the importance of DipM-mediated remodeling for proper septal constriction.

The pronounced envelope defects observed in *B. abortus* prompted us to examine PG homeostasis following DipM depletion. HADA labeling revealed misplaced PG accumulation at septa corresponding to the sites of bulge formation, as well as at ectopic poles (Fig. 1B, Fig. 9). These findings link altered PG distribution to the observed morphological defects. One explanation is that loss of DipM impairs the recruitment or activation of PG hydrolases, reducing septal PG turnover and indirectly promoting aberrant PG synthesis. Thus, the phenotype likely results from an imbalance between PG synthesis and degradation rather than increased synthesis alone.

**Fig. 9.**
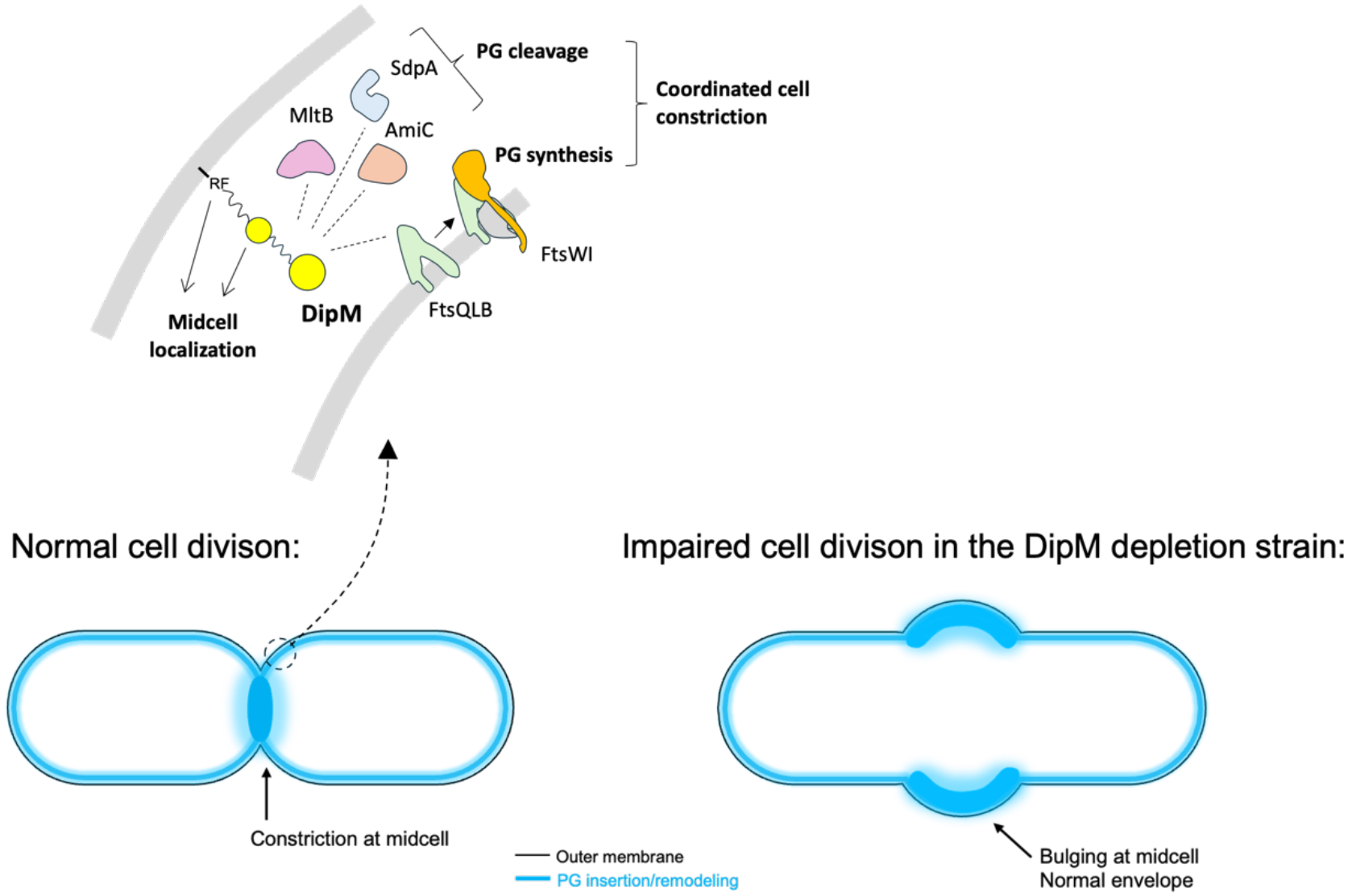
| Cellular model highlighting the difference of envelope growth in the DipM depletion strain compared to the wild-type control. Instead of incorporating PG to generate a constriction, the orientation of the PG incorporation at midcell is altered during DipM depletion, generating a swelling at midcell, instead of constriction. This could be linked to the impairment of coordination between PG cleavage and synthesis, oriented to allow the construction around midcell.

Electron microscopy provided further insight into the underlying defect. Both SEM and TEM revealed an absence of septal constriction in DipM-depleted cells (Fig. 2). Instead of undergoing inward invagination during cytokinesis, cells developed large swellings and ectopic pole-like structures at midcell, indicating a severe defect in division. Notably, TEM did not reveal a marked expansion of the periplasmic space, arguing against a simple accumulation of PG within the septal region. Rather, these observations suggest that DipM depletion affects the spatial organization of the division machinery, by potentially disruptsing the coordination between septal PG synthesis and remodeling.

Notably, a similar bulging phenotype was observed following aztreonam treatment (Fig. S8). Because aztreonam preferentially inhibits the septal transpeptidase FtsI (PBP3) in Gram-negative bacteria ^30,31^, the phenotype we observe here is consistent with defects in cell divison. The similar phenotype of DipM depletion suggests the disruption of pathways involved in septal PG synthesis and remodeling. Together, these results support a model in which DipM is required not only for PG hydrolysis but also for coordinating PG remodeling with divisome function during cell division.

### DipM may coordinate peptidoglycan remodeling and divisome activity through the FtsQLB complex

The distinct morphological phenotype of DipM-depleted *B. abortus* cells provides an important context for understanding the role of DipM in cell division. In model organisms like *E. coli* and *C. crescentus*, defects in cell division generate cell filamentation, a phenotype that allowed the identification of many cell division genes, the *fts* (filamentous thermosensitive) genes ^32,33^. This morphological defect indicates that cell possess an elongasome (promoting cell elongation) and a divisome (generating cell division and new poles). The *fts* mutants are affected for divisome function, but not (or much less) for elongasome function. The divisome includes the FtsQLB complex, which is able to modulate FtsWI activity, generating PG synthesis (including crosslinks) at the division site ^34–36^. By contrast, the elongasome comprises the MreBCD-RodA-PBP2 complex ^34^. Members of the Hyphomicrobiales lack these canonical elongasome components ^20^, suggesting that divisome-associated PG synthesis homologs could contribute not only to cell division but also to polar growth, or that unknown mechanisms are able to control PG synthesis at the growth pole. Consequently, proteins such as FtsWI may need to be dynamically redirected between different growth zones during the cell cycle.

The observation that DipM-depleted cells consistently form bulges at midcell (Fig. 1A) suggests that division-site selection around midcell itself remains functional in the absence of DipM. However, the subsequent growth of the cell envelope appears to be redirected outward rather than inward. Instead of generating septal constriction, PG synthesis is associated with swelling and the formation of ectopic pole-like structures. This phenotype could result from impaired regulation of PG hydrolases, such as lytic transglycosylases or amidases, or altered control of septal PG synthesis, through the potential control of FtsWI by FtsQLB. Several observations support a connection between DipM and divisome regulation. First, depletion of DipM resulted in delocalization of FtsB from its normal constriction site, suggesting that the positioning of the FtsQLB complex is affected in the absence of DipM. Second, structural modeling predicts that FtsI becomes activated when FtsQLB associates with FtsWI (Fig. S9), providing a mechanism of activation similar to that proposed for other SEDS-bPBP complexes ^36–39^. Importantly, this mechanism would not require FtsN, a divisome component that appears to be absent in *B. abortus*.

Our interaction analyses provide additional support for a functional connection between DipM and the divisome. In contrast to its *E. coli* homolog NlpD ^9^, whose interaction network is largely restricted to AmiC and the Tol-Pal complex, DipM from *C. crescentus* interacts with multiple PG hydrolases and with FtsN, consistent with a role in coordinating PG hydrolysis and synthesis during cytokinesis ^17,19^. Preliminary data suggest that *B. abortus* DipM similarly interacts with several PG hydrolases and components of the FtsQLB complex (Table 1 and Fig. 4). Additional candidate interactors included the amidase AmiC and the soluble lytic transglycosylase SdpA. Furthermore, AlphaFold-based interaction predictions identified the membrane-bound lytic transglycosylase MltB as a putative interactor (Fig. S1). Putative interaction of DipM with the FtsQLB complex, AmiC and MltB has been identified through the BACTH assay (Fig. 5). Although these interactions remain to be further validated, together they suggest that DipM is positioned within a broader network connecting PG-remodeling enzymes with the divisome.

We therefore propose that DipM acts as a central coordinator of PG remodeling and divisome activity. In this model, DipM would couple PG hydrolase activity to FtsQLB-dependent regulation of septal PG synthesis. Such a function could be particularly important in *B. abortus*, where the apparent absence of FtsN raises the possibility that DipM contributes to regulatory functions that are fulfilled by FtsN in other bacteria.

### DipM localization mechanisms are partially conserved but adapted to species-specific cellular contexts

The conserved function of DipM across Alphaproteobacteria is accompanied by notable variation in its localization patterns. In *B. abortus*, full-length DipM localized to midcell, and this localization was retained following deletion of both the LysM and dLytM domains (Fig. 6). This contrasts with *C. crescentus*, where LysM domains are required for midcell localization ^10,18,19^, indicating that the molecular determinants responsible for DipM recruitment differ between homologs.

The localization behavior of *B. abortus* DipM in *A. tumefaciens* provides further evidence for species-specific adaptation. Heterologous expression of DipM_Ba_ in *A. tumefaciens* resulted in a localization pattern similar to that of native DipM_At_, with fluorescence detected at both the growth pole and the division site (Fig. 7). Moreover, several truncated forms of DipM_Ba_ retained septal localization (Fig. 7). These findings indicate that DipM localization cannot be explained solely by the presence of the LysM and dLytM domains and instead suggest an important contribution from species-specific interaction networks.

Despite these differences, DipM_Ba_ could functionally integrate into the *C. crescentus* division machinery. Heterologous complementation of a ΔdipM_Cc_ mutant restored a WT-like morphology (Fig. 8), demonstrating conservation of the core DipM function despite divergence in localization determinants. However, predicted association of the protein to the membrane also influenced its activity. Expression of lipidated DipM_Ba_mNG in the ΔdipM_Cc_ strain resulted in elongated stalk formation, whereas the non-lipidated DipM_Ba_^C29A^mNG variant did not produce this phenotype (Fig. 8C). Similar observations have been reported for NlpD in *E. coli*, where loss of lipidation causes morphological defects and cell lysis ^9^. Together, these observations suggest that DipM homologs retain a conserved biochemical function while adapting their membrane association and regulatory interactions to species-specific cell division systems.

The identification of conserved residues outside the canonical LysM and dLytM domains provides further insight into DipM localization. Two highly conserved N-terminal residues, R35 and F36, were found to contribute to localization in *B. abortus*. Mutation analyses showed that localization primarily depends on the positive charge or long side chain at position 35. While substitution of R35 with alanine impaired localization, replacement with lysine preserved it (Fig. 6A). Similar effects were observed in *A. tumefaciens* (Fig. 7), suggesting conservation of the underlying recognition mechanism. We therefore propose that R35 contributes to DipM recruitment through interactions with partner proteins, potentially including MltB. A comparable mechanism has been described in *E. coli*, where an N-terminal arginine of PBP1b is required for interaction with FtsA ^40^. However, although the N-terminal region of NlpD is sufficient for residual septal localization in *E. coli* ^9^, the conserved RF motif identified in DipM is absent from NlpD (Fig. S7), indicating that distinct recruitment mechanisms have evolved despite conservation of overall function.

Overall, the localization data suggest that DipM recruitment combines conserved molecular features with species-specific determinants. The conservation of R35 and its functional importance in both *B. abortus* and *A. tumefaciens* point to a potentially conserved recognition mechanism, whereas the dispensability of the LysM and dLytM domains for *B. abortus* localization indicates that the proteins can exploit different cellular interaction networks to reach the division site.

Our results indicate that DipM coordinates PG remodeling with cell division, a conserved function among Alphaproteobacteria despite divergence in its localization and interaction networks. In *B. abortus*, DipM is essential for viability, septal constriction, and cell envelope integrity, and its depletion causes constriction defects and ectopic pole-like structures. DipM may promote septal PG remodeling by linking PG hydrolases to the FtsQLB divisome complex, a role that could be especially important in *B. abortus*, which appears to lack FtsN. While DipM function is conserved across *B. abortus*, *A. tumefaciens*, and *C. crescentus*, the underlying molecular mechanisms differ. Future studies should test the functional interchangeability of DipM homologs and determine whether their localization is governed by intrinsic protein features or host-specific divisome architecture. Comparative analyses of DipM interactomes will further clarify how a conserved PG-remodeling factor has adapted to diverse modes of cell division and growth.

## Material & Methods

### Bacterial strains

*Brucella abortus* 544 was the wild type (WT) strain used in this study. This strain has been modified to be resistant to nalidixic acid (Nal_R_). All the *B. abortus* strains were grown in liquid or solid tryptic soy broth (TSB) medium at 37°C. When required, the appropriate antibiotic was added to the medium with the following concentrations in *B. abortus*: kanamycin sulfate (Kan) at 50µg/ml for plasmidic born cassette or 10µg/ml for genomic encoded resistance cassette; chloramphenicol (Cm) at 10 µg/mL; carbenicillin (Carb) at 50 µg/mL, nalidixic acid sodium salt (Nal) at 25 µg/mL. *E. coli* strains were cultured in Lennox lysogeny broth (LB) medium at 37°C on shaking. When required, the appropriate antibiotic was added to the medium with the following: Kan at 50µg/ml, Cm at 20 µg/mL; Carb at 50 µg/mL.

### Strain construction

All strains used during this study are listed in *Table S2*.

The first step of the strain construction was the amplification of the desired DNA fragments using specific primers (*Supplementary Table S4*). Preparative PCR products were used for complementation mutants. Concerning deletion mutants, two preparative PCR products were amplified. These PCR products correspond to a fragment located upstream and a fragment located downstream the sequence to be deleted. Fragments were amplified from purified *B*. *abortus* 544 gDNA using Q5 High-Fidelity DNA Polymerase (New England Biolabs). By Joining PCR, these two PCR products were concatenated. The resulting amplicons were first purified using NucleoSpin^®^ Gel and PCR Clean-up (Macherey-Nagel) according to the manufacturer protocol, and then restricted, if necessary, as well as the plasmids, with the appropriate restriction enzymes. Deletion was done using pNPTS138 (integrative plasmid in *B. abortus*); complementation was done using pMR10 (replicative plasmid in *B. abortus*), restricted with the appropriate restriction enzyme. Digestion was performed at 37°C for 30 min and the enzyme was inactivated following the manufacturer’s instructions. Ligation (T4 DNA ligase, Promega) was achieved by incubated ON at 18°C.

Transformation was initiated adding ligation product to 50 µL *of E. coli* DH10B by heatshock at 42°C. Plates were incubated ON at 37°C. DH10B clones positive in blue-white screening were screened by PCR using GoTaQ DNA polymerase (Promega). Selected clones underwent plasmid extraction using NucleoSpin® Plasmid EasyPure (Macherey-Nagel) and plasmids were verified by sequencing. *E. coli* S17-1 strains were transformed with the selected plasmids. Plasmids used during this study were listed in *Table S3*.

To allow conjugation, 50 µL of *E. coli* S17-1 overnight culture and 1 mL of *B. abortus* culture were mixed, centrifuged (8,000 x *g*, 2.5 min) and washed with TSB medium. Pellet was resuspended in 100 µL TSB medium and a droplet was placed TSB medium plate. The plate was incubated 4h at 37°C in case of a complementation and ON at RT for 24h in case of an integrative plasmid. After incubation, about ¼ of the dry droplet was plated on TSB medium supplemented with Nal and the appropriate selection antibiotic. Plates were incubated at 37°C for four days. Colonies were streaked on TSB medium supplemented with the proper antibiotic and incubated two days at 37°C. This was the last step for the construction of complementation strains. Regarding deletion strains, bacteria were plated on TSB medium containing 5% Sucrose. After incubation at 37°C for four days, clones were streaked in parallel on TSB-5% Sucrose and TSB-Antibiotic (plasmid selection) plates and incubated for two days at 37°C. Clones growing on the TSB-5% Sucrose plate, but not on the antibiotic plate were selected and screened by PCR using GoTaQ DNA polymerase (Promega). Conjugation with pMR10 in *A. tumefaciens* or *C. crescentus* was performed similarly, with 50 µL of *E. coli* S17-1 overnight culture and 1 mL of *A. tumefaciens* culture in LB medium at 30°C, or 50 µL of *E. coli* S17-1 overnight culture and 1 mL of *C. crescentus* culture in PYE medium at 30°C, with incubation of selection plates for two days

### Microscopy

For microscope slide preparation, 2 µL of the sample preparation was placed on PBS-agarose 1% pads, covered with a thin cover slip and sealed with a VALAP mixture (1/3 Vaseline - 1/3 Lanoline - 1/3 Paraffine). Pictures were taken with an inverted microscope Nikon Eclipse Ti2 equipped with a phase-contrast objective Plan Apo λ DM100XK 1.45/0.13 PH3 or a Hamamatsu C13440-20CU ORCA-FLASH 4.0.

For long time-lapse analysis, 2 µL of bacterial culture in exponential phase in TSB medium was placed on TSB-agar pads covered with a thin cover slip and sealed with a VALAP mixture. The pad was placed in the microscope (Nikon Eclipse Ti2) at 37°C and 95% humidity for a period of 5h. Pictures were taken with an interval of 10 min.

Images were analyzed using FIJI v.2.0.0 ^41^, a distribution of ImageJ. Bacteria were detected and analyzed using the ImageJ plugin MicrobeJ ^42^ and the look-up table (LUT) were adjusted to reach the best signal–noise ratio. For demograph analysis, bacteria were detected and analyzed using MicrobeJ. Only isolated bacteria were taken into account, aggregates were excluded from the analysis. If necessary, small aggregates or incorrectly selected bacteria were manually removed from the analysis. Only the bacteria containing one focus the old pole marker PdhS-mCherry were retained for the analysis. Due to technical variability (e.g. thickness of the agarose pad), different time of exposure, LUT, tolerance for focus detection and minimal fluorescence intensity were used for the different analyses.

### Immunofluorescence

Fluorescence microscopy was used to visualize the S-LPS and R-LPS. The labeling was performed starting with liquid cultures at exponential phase (OD 0.3 to 0.6). These were washed (8,000 x *g*, 2.5 min) twice with phosphate-buffered saline (PBS), before being resuspended in a hybridoma culture containing the appropriate primary antibody at a volume 1/5 of the starting culture volume. Labeling of the S-LPS was performed using A76/12G12 mouse IgG1 targeting *Brucella* S-LPS, while R-LPS labeling was done using A68/03F03/D05 mouse IgG2b targeting *Brucella* R-LPS. The samples were incubated at RT for 45 min on a rotating wheel. Afterwards, they were washed twice with PBS and resuspended in a PBS preparation containing the appropriate second antibody at a 1:500 dilution and incubated at RT for 60 min on a rotating wheel. The following secondary antibodies were used: goat anti-mouse IgG H+L AlexaFluor 514 and goat anti-mouse IgG2b AlexaFluor 488. Finally, bacteria were washed twice with PBS and resuspended in PBS.

### Depletion

pKSKJMP was constructed using the pJMP1339t2 ^22^ and the pJMP1039 (Addgene Plasmid #119239), in order to create a single plasmid (pKS Kan) harboring the dCas9, the Tn7 transposase and the sgRNA guide ^43^, integrated at the non-essential *bfr2* locus. Single guide RNAs (sgRNAs) were designed with Benchling and chosen on the minus strand of the target promoter ^22^, then assembled on the BsaI sites of the pKSKJMP. Primers that will be transcribed to sgRNA were hybridized by adding 1 μl of each primer (100 μM) to 5 μl of CutSmart 10X buffer (NEB) and scaled up to 50 μl with ddH2O. The mix was then heated at 95 °C for 5 min and let cool down at room temperature (RT).Annealed oligos (1 μl) were used for ligation with the BsaI restricted plasmid. Cloning steps until conjugation with Brucella were made as described above.

### HADA labelling

*B. abortus* strains were grown to reach exponential phase (OD between 0.3 and 0.6). 1 mL of culture was centrifuged (8,000 x *g*, 2.5 min), the supernatant was discarded, and the pellet was resuspended in 50 µL of TSB supplemented with HADA (0.4 mM) ^44^ (and ACTH in case of depletion). HADA labelling was performed at 37°C at shaking for 10 min. 1 mL of ice-cold 80% EtOH was added for fixation for 20 min at -20°C. Ethanol and HADA excess was removed by washing twice with PBS and resuspended in PBS.

### Growth curve

Samples were prepared by diluting the pre-cultures in TSB to an OD of 0.1. 200 µL of each condition were placed in technical triplicate in a 96 well plate. Biological triplicates for each sample were as well performed. Fresh TSB was used as blank solution and sterile PBS was added between the wells to avoid evaporation issues during the read. The plate was introduced in the Epoch2 Microplate Spectrophotometer (BioTek); and the OD_600nm_ measures were taken every 30 min for 48h or 72h at 37°C. Data was analyzed using Microsoft Excel (Microsoft Corporation, 2018) and GraphPad Prism 11.0.0.

### BACTH

The bacterial two-hybrid (B2H) system adapted to the periplasmic environment ^28^ was used to construct a range of two-hybrid plasmids. The coding sequence for the genes of interest were amplified by PCR from purified *B*. *abortus* 544 gDNA using Q5 High-Fidelity DNA Polymerase (New England Biolabs) using the primers listed in *Table S3*. Genes from periplasmic proteins or lipoproteins were adapted to present fusion to the T18 or T25 fragment and a transmembrane domain. PCR products were digested with the respective restriction enzymes, purified and cloned in the plasmids of interests (pUT18, pUT18C, pKT25, pKNT25). Transformed *E. coli* DH10B were plated on LB agar supplemented with Carb (50µg/ml) or Spectinomycin (50µg/ml). Positive clones were selected by colony PCR, as described above, and sequenced for control. Plasmids of interest were co-transformed *E. coli* K-12 Δ*cya.* Bacteria were plated on LB agar plates supplemented with X-Gal (5-bromo-4-chloro-3-indolyl-β-D-galactopyranoside, 40 µg/ml), IPTG (isopropyl-β-D-thiogalactopyranoside, 0.5 mM), Carb (50µg/ml) and Spec (50µg/ml) and incubated ON at 30°C. Liquid cultures were prepared, starting with a single colony from the co-transformation plate. After incubation at 30°C until late exponential phase, a drop of 5 µL was plated on MacConkey agar (supplemented with maltose (1%), Carb (50µg/ml) and Spec (50µg/ml)) or LB agar (supplemented with X-Gal (40 µg/ml), IPTG (0.5 mM), Carb (50µg/ml) and Spec (50µg/ml)). Plates were incubated 24-72h at 30°C.

### β-galactosidase assay

Cell density was measured by diluting over-night cultures 1:5 at OD_595nm_ using a plate reader (SpectraMax® iD3, MolecularDevices). 200 µL over-night culture were transferred to a chloroform resistant plate and cells were permeabilized by adding 3.5 µL of 0,1% SDS and 10 µL of chloroform. Plate was incubated at RT for 40 min at shaking, allowing chloroform evaporation. 20 µL of permeabilized cells were trasnferred to a new plate containing 105 µL PM2 buffer (70 mM Na_2_HPO_4_, 30 mM NaH_2_PO_4_ H_2_O, 1 mM MgSO_4_, 0.2 mM MnSO_4_, pH 7.0) and 100 mM β-mercaptoethanol. 0.1 % ortho-nitrophenyl-β-galactoside (ONPG) was added at T0, and incubated at RT until control medium turned yellow. The reactions were stopped with 50 µL 1 M Na_2_CO_3_. The optical densities at 405 nm were recorded for each sample using a plate reader (SpectraMax® iD3) and the specific activity was calculated with the formula: Miller units = [(OD_405*sample*_ – OD_405*control*_)/(OD_595*sample*_ – OD_595*control*_)xt]×1000, where t is the time in minutes needed for color formation.

### Western Blot

Starting from a *Brucella* culture in exponential phase (OD between 0.3 and 0.6), samples were prepared to be at an OD_600nm_ of 10. Samples were centrifuged (8,000 x *g*, 2.5 min), the supernatant was discarded, and a PBS wash was executed. The samples were resuspended in ¾ of the final volume in PBS and bacteria were inactivated for 1h at 80°C. ¼ of the final volume of loading buffer (1M Tris-HCl pH 6.8, 10% SDS, Glycerol, β mercapto-ethanol, 1% Bromophenol blue, dH2O) was added, and the samples were boiled for 20 min at 95°C. 10 µL of sample were loaded in a SDS PAGE gel, made out of the stacking and the running gel. The migration was performed at 200V (constant) for 45 min. Proteins were transferred on nitrocellulose membrane using a Transblot turbo Bio-Rad machine (25V, 30 min) and blocked afterwards in a PBS solution with 0.05% Tween-20 and 5% milk (Nestl, Foam topping) at 4°C ON under agitation. The membrane was washed 3 times for 10 min with PBS-Tween 0.05% before adding the primary antibody (anti-*mNG* antibody (1:100)) contained in 5 mL PBS-0.05%Tween-0.5%milk and incubating at RT for 1h. After three PBS-0.05%Tween washes, the membrane was incubated at RT for 1h in 5 mL of PBS-0.05%Tween-0.5%milk with the goat secondary antibody anti-mouse (1:5000). The membrane was washed 3 times for 10 min. A mix of the peroxide and luminol solution (1/1) was added to the membrane to allow protein detection and the revelation was performed using Clarity Western ECL Substrate (Biorad) and Amersham Imager 600 (GE Healthcare Life Sciences). Similar method was used for Western blots targeting the mNG, except samples were normalized to an OD_600nm_ of 20, the membrane was incubated with the primary anti-mNG antibody (1:1000) solutions at RT for 3 h and the pig secondary antibody anti-rabbit (1:5000) for 1 h.

### Pulldown assay

Bacterial cultures were grown until reaching exponential phase (0.3-0.6). Cells were harvested by centrifugation in 50 mL tubes at 3,880 × *g* for 20 min at 4°C. Cell pellets were resuspended in TSG buffer (50 mM Tris-HCl pH 7.5, 100 mM NaCl, 10% glycerol). The pH of the buffer was adjusted depending on the bait protein to be at least one pH unit away from its predicted isoelectric point. Pellets were washed 3 times by resuspension in TSG buffer, followed by centrifugation at 16,000 × *g* for 10 min at 4°C. Pellets were stored at -80°C. Frozen pellets were resuspended in freshly prepared lysis buffer (Cell Lytic™ B (10x), 1 M MgCl₂, Ready-Lyse™ lysozyme, DNase I (10 mg/mL), 0.5% DDM, EDTA-free protease inhibitor and dH_2_O. Cell suspensions were incubated for 15-30 min at room temperature with shaking at 750 rpm. 0.1 µm silica beads were added, tubes were sealed with parafilm and subjected to mechanical disruption using a bead beater at maximum speed for 20 min. Following bead beating, samples were further lysed by sonication using cycles of 15 sec at 60% of max amplitude, followed by 45 sec rest, for a total sonication of 16 cycles. Lysates were clarified by centrifugation at 25,500 × *g* for 15 min at 4°C and kept on ice.

To equilibrate beads, 25 µL of mNeonGreen-Trap magnetic agarose beads (Chromotek) were resuspended in ice-cold TSG buffer. Supernatant was removed using a magnetic stand. Sequential loading on beads was performed. Protein sample (500 µL) was added to the beads and put on rotating wheel for 1h at 4°C. Supernatant was removed and the previous step was repeated until all the sample was added. Last loading was kept on rotating wheel ON at 4°C. Beads were washed 6 times with TSG buffer supplemented with 0.02% DDM. After washes, acidic elution buffer (200 mM glycine pH 2.5) was added and mixed for 60 sec. Supernatant was removed by magnetic hold and neutralizing buffer (1M Tris HCl pH 10.4) was added.

For ferrimagnetic beads coupled with Strep-Tactin^®^ XT (IBA), 10 µL of beads were equilibrated twice with 500 µL of 1x buffer W from the MagStrep^®^ Strep-Tactin^®^ XT bead-based protein purification (IBA). Protein sample was added to the beads and incubated for 10 min under gentle inversion using a roller. Following incubation, magnetic separator was used to retain the beads and remove supernatant, and fresh lysate was added. This procedure was repeated until the entire lysate volume had been processed. Followed binding, beads were washed twice with buffer W. For elution, beads were resuspended in buffer BXT and incubate for 10 min. Beads were retained on a magnetic separator, and the supernatant containing the eluted target protein was transferred. Protein concentration was subsequently quantified using a Qubit^®^ 2.0 fluorometer with the Qubit^®^ Protein Assay Kits (Invitrogen) according to the manufacturer’s instructions.

### Protein digestion

The samples were treated using Filter-aided sample preparation (FASP) using the following protocol:

To first wash the filter, 100 µl of formic acid 1 % were placed in each Millipore Microcon 30 MRCFOR030 Ultracel PL-30 before centrifugation at 20000 rcf for 15 minutes. For each sample, 10µg of protein adjusted in 100 µl of urea buffer 8M (urea 8 M in buffer Tris 0.1 M at pH 8,5) were placed individually in a column and centrifuged at 20000 rcf for 15 minutes. the columns were washed three times by adding 200 µl of urea buffer followed by a centrifugation at 20000 rcffor 15 minutes. Discard the filtrate. For the reduction step, 100 µl of 8 mM dithiothreitol (DTT) were added and mixed for 1 minute at 400 rpm with a thermomixer before an incubation of 15 minutes at 24 °C. Samples were then centrifugated at 20000 rcf for 15 minutes, wash the filter was by adding 100 µl of urea buffer before another centrifugation at 20000 rcf for 15 minutes. An alkylation step was performed by adding 100 µl of 50 mM iodoacetamide ((IAA), in urea buffer) in the column and mixing at 400 rpm for 1 minute in the dark before an incubation of 20 minutes in the dark and a centrifugation at 20000 rcf for 10 minutes. To remove the excess of IAA, 100 µl of urea buffer were added and the samples were centrifugated at 20000 rcf for 15 minutes. To quench the rest of IAA, 100 µl of DTT were placed on the column, mixed for 1 minute at 400 rpm and incubated for 15 minutes at 24 °C before centrifugation at for 10 minutes. Discard the filtrate. To remove the excess of DTT, 100 µl of urea buffer were placed on the column and centrifuged at 20000 rcf for 15 minutes Wash the column three times by adding 100 µl of sodium bicarbonate buffer 50 mM ((ABC), in ultrapure water) followed by a centrifugation at 20000 rcf for 10 minutes. The digestion process was performed by adding 80 µl of mass spectrometry grade trypsin (1/50 in ABC buffer) in the column and incubate at 300 rpm overnight at 24°C. The Microcon columns were placed on a new collector tube and centrifuged at 20000 rcf for 15 minutes. 40 µl of ABC buffer were placed on the column before centrifugation at 20000 rcf for 15 minutes. Trifluoroacetic acid (TFA) were added to the contain of the Tube to obtain 0.2 % TFA. The samples were dried in a SpeedVac up to 20 µl and transferred in an injection vial.

### Mass Spectrometry

The digest was analyzed using nano-LC-ESI-MS/MS tims TOF HT (Bruker, Billerica, MA, USA) coupled with an UHPLC nanoElute 2 (Bruker). Peptides were separated by nanoUHPLC (nanoElute2, Bruker) on a 150 μm ID, 25 cm, 1.5 μm C18 column (PepSeq, Bruker). CaptiveSpray emitter with preassembled union was used to connect the column to the CaptiveSpray source (Bruker). LC mobile phases A was water with 0.1% formic acid (v/v) and B ACN with formic acid 0.1% (v/v). Samples were loaded directly on the analytical column at a constant pressure of 800 bar. The digest (700ng) was injected, and the organic content of the mobile phase was increased linearly from 5% B to 27 % in 44 min at a flow rate of 600 nl/min, from 27 % B to 35% in 5 min, from 35% B to 95 % in 1 min. Data acquisition on the tims TOF HT was performed using Hystar 6.3. Mass-spectrometric analysis were carried out using the data-independent parallel accumulation serial fragmentation acquisition method (DIA-PASEF) ^45^. The dia-PASEF acquisition scheme was 1 MS1 ramp, 6 MS2 ramps with 18 windows. Mass range was 300 to 1200 and ion mobility was set from 0.6 to 1.4 1/K_0_. Data analysis was performed using Mascot 2.8.1 (Matrix Science) Tandem mass spectra were extracted, charge state deconvoluted and deisotoped by Data analysis (Bruker) version 5.3. All MS/MS samples were analyzed using Mascot (Matrix Science, London, UK; version 2.8.1). Mascot was set up to search the Brucella Abortus proteome database (UNIPROT) and a database from common protein contaminants (cRAP - The common Repository of Adventitious Proteins) assuming the digestion enzyme trypsin. Mascot was searched with a fragment ion mass tolerance of 0.050 Da and a parent ion tolerance of 15 PPM. Carbamidomethyl of cysteine was specified in Mascot as fixed modifications. Oxidation of methionine and acetyl of the n-terminus were specified in Mascot as variable modifications. Scaffold (version Scaffold_5.1.1, Proteome Software Inc., Portland, OR) was used to validate MS/MS based peptide and protein identifications. Peptide identifications were accepted if they could be established at greater than 97.0% probability to achieve an FDR less than 1.0% by the Percolator posterior error probability calculation (Käll, L et al, Bioinformatics, 24(16):i42-i48, Aug 2008). Protein identifications were accepted if they could be established at greater than 57.0% probability to achieve an FDR less than 1.0% and contained at least 2 identified peptides. Protein probabilities were assigned by the Protein Prophet algorithm (Nesvizhskii, Al et al Anal. Chem. 2003;75(17):4646-58). Proteins that contained similar peptides and could not be differentiated based on MS/MS analysis alone were grouped to satisfy the principles of parsimony. Proteins sharing significant peptide evidence were grouped into clusters.

### Scanning electron microscopy (SEM)

Bacterial cultures were grown until reaching exponential phase (OD ± 0.5). Bacteria were fixed for 1h at RT on rotating wheel with 2.5% glutaraldehyde added to the culture. Samples were then washed twice at 8,000 x g for 10 min with 0.1 M cacodylate buffer, before being resuspended in 1 mL 0.1 M cacodylate buffer. Samples were stored at 4°C until further processing. Cells were deposited ON onto poly-L-lysine-coated coverslips (1 mg/mL), then washed three times for 5 min in 0.1 M cacodylate buffer and post-fixed with 2% osmium tetroxide in 0.1 M cacodylate buffer for 1h. Samples were washed three additional times, before being dehydrated through a graded acetone series (50%, 70%, 95%, and 3×100%) for 15 min at each step. Critical point drying was performed using a EM CPD030 system (Leica Microsystems), allowing the substitution of acetone with liquid CO₂ prior to vaporization. Samples were subsequently sputter-coated with a 20 nm platinum layer using an EM MED020 metallizer (Leica Microsystems). Imaging was carried out with an ESEM Quanta F200 (Thermofisher Scientific) scanning electron microscope equipped with an Everhart–Thornley secondary electron detector.

### Transmission electron microscopy (TEM)

Bacterial cultures were grown until reaching exponential phase (OD ± 0.5). Bacteria were washed twice at 5.400 x g for 10 min with PBS. Pellets were resuspended in 500 µL PPG solution (PBS, 1.8% paraformaldehyde (PFA), 2.5% gluteraldehyde) for fixation 1h at RT on rotating wheel. Samples were washed twice (8,000 x g, 2.5 min) in 0.1 M cacodylate buffer and finally resuspended in 1mL 0.1 M cacodylate buffer. Samples were post-fixed for 1 h at RT in a solution containing 1% osmium tetroxide and 1.5% potassium ferrocyanide, then washed and incubated in an additional bath of 1% osmium tetroxide for 1h at RT. Following a final wash in water, samples were stained with a 1% uranyl acetate solution for 2h at RT. After washing, samples were progressively dehydrated through a graded ethanol series consisting of eight steps from 35% to 100% ethanol, with each step lasting 20 min. Ethanol was then replaced by 100% propylene oxide, and the pellets were progressively infiltrated with epoxy resin (AGAR100, Agar Scientific). After 3h at RT, the resin was replaced with fresh resin, and samples were polymerized at 60°C for 72 h. Samples were subsequently sectioned using an UC6 ultramicrotome (Leica). Ultrathin sections (50–70 nm) were cut and collected on 200-mesh copper grids coated with Formvar/carbon. Grids were counterstained with filtered lead citrate (0.026%) for 5 min at RT and examined using a Tecnai 10 transmission electron microscope operated at 100 kV (FEI, Thermo Fisher Scientific, Waltham, MA, USA), equipped with a Veleta 14-bit camera.

## Acknowledgments

We thank M. Waroquier, C Desy, M. Coclet for technical support; E. Carlier and K. Willemart for logistic support of the BSL-3 facility; G. C. Demazy for the MS sample preparation; J. De Stercke for construction of the pKSKJMP; F. Renzi and A. Polissi for sharing the periplasmic BACTH plasmids. AI (Copilot) was used to assist with grammar correction, sentence structure, and improvements to the clarity and readability of the text during the writing of this study. All scientific content, interpretations, analyses and conclusions were developed and checked by the authors. A.V. was supported by an Aspirant (FNRS) PhD fellowship. K.P. was supported by a Chargé de Recherche grant fellowship from FNRS. This publication is supported by the Walloon Region as part of the funding for the FRFS-WELBIO strategic axis (X.1512.24). The work was also supported by PDR grants T.0058.20 and T.0068.24 from FRS-FNRS, as well as Concerted Research Action 17/22-087 and 22/27-128 from the Fédération Wallonie-Bruxelles.

## Author contribution

A.M. performed investigation in *A. tumefaciens* and *C. crescentus.* F.B. assisted in the investigation for Pulldown assays and the FtsB localization. K.P. developed the Pulldown protocol. L.W. adapted the AF-pool method for this study. M.D. and P.R. performed the MS analysis. E.H. and D.J. performed the EM sample preparation and image acquisition. A.V. performed all the other experiments and data analysis. A.V. and X.D.B. designed the experiments and wrote the manuscript (original draft, editing and review). X.D.B supervised A.V.; A.M. and F.B. were supervised by A.V.. Funding acquisition: X.D.B.

