## Supplementary data for "DipM organizes cell division in the *Brucella abortus* pathogen"


**Figure S1 | DipM might interact with the lytic transglycosylase MltB.**

**Figure S2 | Additional DipM truncated versions localization in *B. abortus*.**

**Figure S3 | Sequence alignment of *dipM* and homologues of comparable size.**

**Figure S4 | DipM-truncated-versions fusion to the mNG present their expected size.**

**Figure S5 | DipM mid-cell localization in a *B. abortus* Δ*mltB* strain is attenuated compared to localization in a WT background.**

**Figure S6 | $DipM_{Ba}$ localizes in the OM / periplasm in *E. coli,* without accumulating at the septum.**

**Figure S7 | Sequence alignment of *dipM* and homologues in *Agrobacterium* sp., *Caulobacter* sp. and *Escherichia coli*.**

**Figure S8 | Effect of Aztreonam treatment on *B. abortus* morphology.**

**Figure S9 | Modeling of FtsQLB and FtsWI complexes of *B. abortus*.**

**Table S1 | DipM might interact with actors of the divisome complex, such as the FtsQLB complex and autolysins**

**Table S2 | List of strains used in this study.**

**Table S3 | List of plasmids used in this study.**

**Table S4 | List of primers used in this study.**

**Table S5 | Table of ORF investigated in this study**

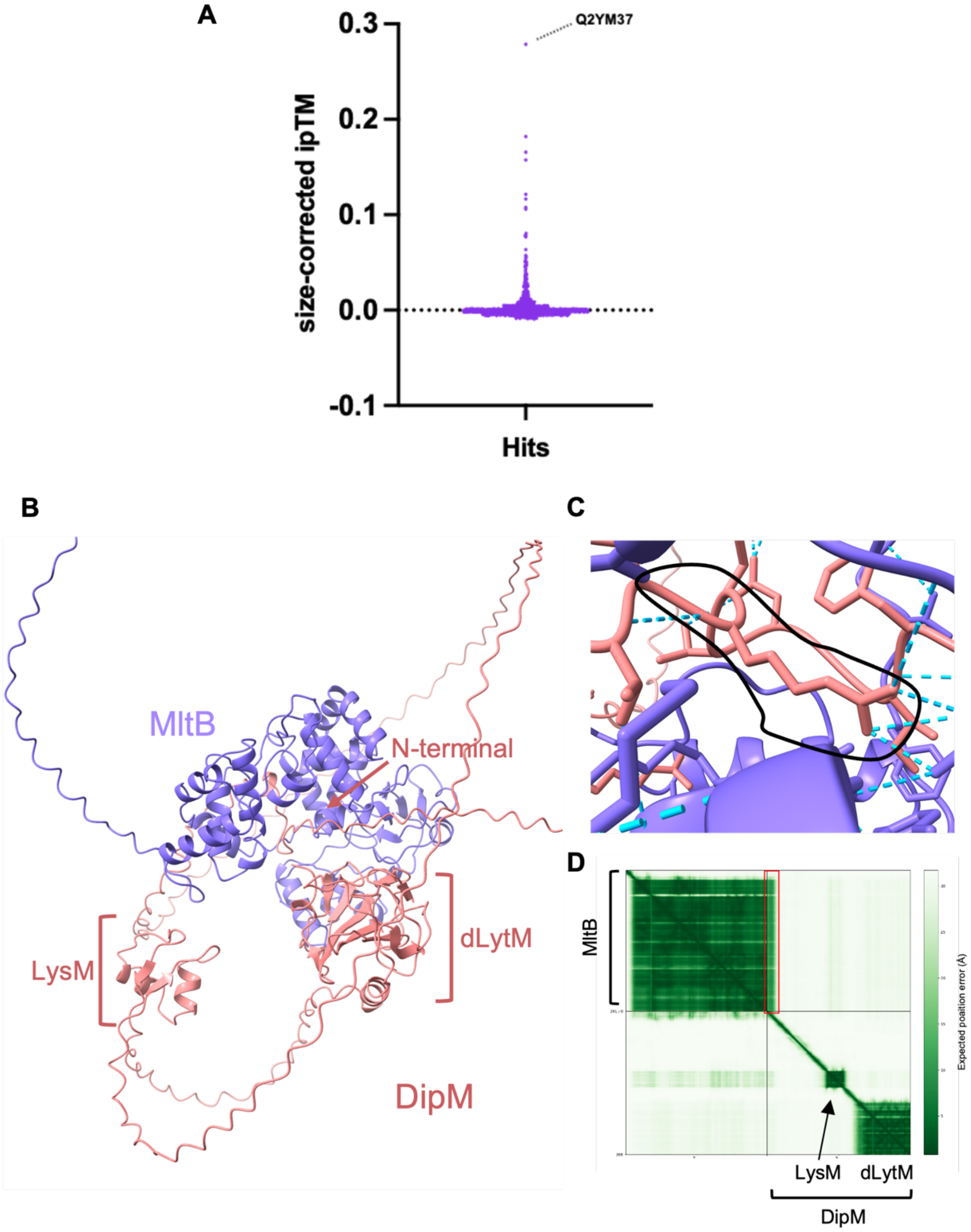


**Fig. S1 | DipM might interact with the lytic transglycosylase MltB.** (A) The AF pool prediction method as described by Todor *et al.* [26] was run for DipM against the proteins localized in the periplasmic environment. Size-corrected ipTM were calculated as described previously [26] and values over 0.2 are seen as pertinent. Each hit is represented by one dot, plotted following the size-corrected ipTM value. One hit is notable with an ipTM of 0.278: Q2YM37, coding for a lytic murein transglycosylase, MltB. (B) DipM and MltB AF prediction. Domains are labelled for DipM: LysM domain and M23 peptidase / dLytM domain (ipTM = 0.33; pTM = 0.52). (C) Zoom on the N-terminal region of DipM, the R35 residue (incircled in black), is predicted to form H-ponds with several residues in MltB. (D) PAE matrix of MltB and DipM AF prediction indicates low position error for interaction at N-terminus of DipM (red box).

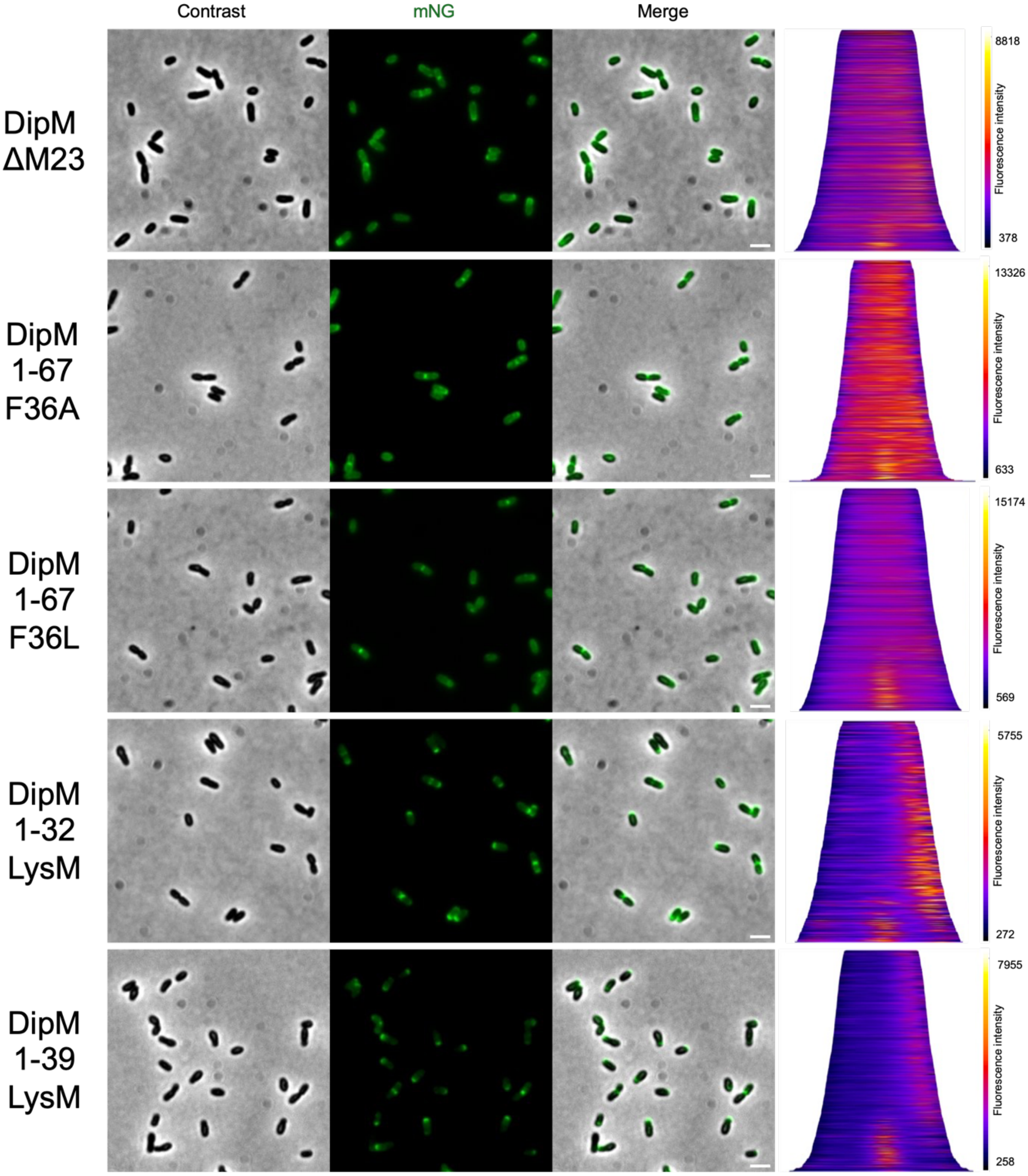


**Fig. S2 | Additional DipM truncated versions localization in *B. abortus*.** Deletion of the M23 peptidase domain did not impair localization at the division site. Point mutation of F36 did not greatly impact localization. The LysM domain on its own was able to localize at midcell, as well as at the growing pole. The right panels show demographic representations of mNG localization. Cells are aligned based on their length (smallest on top; old pole on the left). The graphs correspond to one representative experiment (number of bacteria: DipM ΔM23 n=1466, DipM 1-67 $_{F36A}$ n=423, DipM 1-67 $_{F36L}$ n=1081, DipM 1-32 LysM n=378, DipM 1-39 LysM n=932). Scale bar: 2 µm

```
Pseudomonas sp.       -----MRMRVSPKSGSSVARAVAAVLLASAAAGCSSDASRFSGIFSD--DNLTTASIGRS      53
Agrobacterium sp.     -----MRMRHSSKIGKSVAKMFAAALLASVATGCSSDATRFSGLFSSGPDRMTTASIPAR      55
Caulobacter sp.       -----MRMKSSPKFGKSVIKFAVAALLASAATGCSSDATRFSGLFSKS-DNITTASIPQR      54
Rhizobiaceae          -----MQSTILIRNRRRLAHGAAILLLAGMSAGCSSDLMRFDHGLS---SN----NAA--      46
Bartonella sp.        -----MRLKVMSKASHRYLRTAALFILAGFAAGCSSGTQRFTDS-------FYTGATA--      46
Bacillus subtilis     -----MRKTVLHHTSERLLRHSAVILLAGLVAGCSGDMTRFTDG-------LTTGSTN--      46
Daeguia caeni         MGELKMRIPVLQHRTRRLLRNVAIVMIAGFGAGCSADMTRFTDG-------IFTGSTA--      51
Brucella abortus      -----MRLPILQHTSERLLRNVAIVLIAGFGAGCSADTMRFTDG-------IFTGSTS--      46
Ochrobactrum          MDELNMRFPILHHTSERLLRNVAIVLIAGFGAGCSSDTMRFTDG-------IFTGSTS--      51
Nitratireductor       -----MRIKVLGIDGRDFARMTAILAAGSFLAGCSSGAMRFDEE-------IFTASTA--      46
Phyllobacterium       -----MRLSTLNKASRRLALNAAILTIAVAAAGCSSGVQRFTSADF---SSG-----YSD      47
Rhizobiaceae          -----MQVRVLKRNGLRLSQGVAVLFLAGISAGCSSA--RFG--GT---DDFMTASTTP-      47
Mesorhizobium         -----MRFNILKANGRSLARSGAALILAGVAAGCSSSVARFGGGGV---DDLFTASTS--      50
Aquamicrobium         -----MQFSVLKAKGRNLARGCAVLVVAAAASGCSSGAMRFADGL----DGVTTASTPQA      51
                           *:               .    .   :***.   **

Pseudomonas sp.       ---SVNGQPPVPSADVAGSS---MPVSQQPDYASRQ-QAVSQPYPSQPG-YDPMS--TSS      103
Agrobacterium sp.     QGGGAYGQAPVPQGDMNGGYASAAPQ---GGYANQN-MA-ANSYP-SSGGYGGGVQPSTA      109
Caulobacter sp.       QGGGAYGRAPTPQADLGSGQAQALPPIPRNDYGSRN-TAMAQPYPGNSGGYTS---PA-R      109
Rhizobiaceae          -QQPVYAQQQ-------AAPVYQDPQAYPGDYTSAQPEYLDQTTTASINRA---------      89
Bartonella sp.        NQQQAINKQA--------GYQQ--------------------------------------      60
Bacillus subtilis     NQRAVMQSQN-------QSYQQ------NNNAGNY-PV------------------APAT      74
Daeguia caeni.        RQQHVMHAQP-------AN----------NTYAAA-PI------------------A-AA      74
Brucella abortus      SQP--VAQQP-------AG----------NVYASA-PV------------------A-SA      67
Ochrobactrum          NQR--VAQQP-------AG----------DVYASA-PI------------------A-PA      72
Nitratireductor       NQRAILGAAV-------DQPFP-------GDVSPR-PAPVDRTYTGSVNRR-----AVEP      86
Phyllobacterium       NQRSIMQAQN-------TGPQPYT-PPV--D-------------------------STQT      72
Rhizobiaceae          NQREIIRPNG-------DMG--AA-PQSAGNYDNQ-GY------------------IGSQ      78
Mesorhizobiu          NQQSIINQPQ-------AYP---------GDTQAA-PL------------------VA--      73
Aquamicrobium         NVGSYGQPSQ-------PYP---------GDVATQ-QP------------------VYNG      76


Pseudomonas sp.       SSPARAAVQRSELASPAASA-------Q-APASAARQEALAQPFPTAPAATARKTQP---      152
Agrobacterium sp.     RSASASPVQRSELSAPP--------AVA-SRDPSTRNEAMAQPFPSAQRPAAPSLAAPAQ      160
Caulobacter sp.       TASAPVAVQRSELAAPTGAGVQRNAAPM-ARDPATRQEALAQPFPGRQQAANTLVAPS--      166
Rhizobiaceae          -PAARQGLVRSTVRPDRRAPVPSVNVG--AAAPVARQ-----PFPQQPA-----QQ----      132
Bartonella sp.        MPQTTGSIQSSELPPVAGQPSYQAAQS-----------------QSQPT-----YSSSP-      97
Bacillus subtilis     QRIASGNVQRNDLPPVGAAA--PMAAA--------QT-----N-VQNTV-----QSVRDQ      113
Daeguia caeni         PRGS--AVQRSTLQPVS---SAPLAEPAPQA---------------APV-----ASGS--      107
Brucella abortus      PPVSSGTVQRNSLPPVS---SAPL---------------------GAPV-----AAASTQ      98
Ochrobactrum          PRVSSGTVQRNSLPAPSAVSSAPMAAPVAAA----RQ-----S-VQAPV-----AAASTQ      117
Nitratireductor       VAVGTAGVQRQTLPPAAREPMPARPVEVARAEPVAND-----R-MAVPA-----AP--RQ      133
Phyllobacterium       ASVSRGGVQRSSLPPVGAVSTSSL--------PPVSS-----E-PQRPA-----L-----      108
Rhizobiaceae          AAPASGGVTRGELAPVSNASSAPA---------QPTQ-----T-ASIP------L-----      112
Mesorhizobium         --SNSGSVSRGSLQPVSSQPLPAPVA---QAPAMAPA-----V-AQAPA-----L-----      112
Aquamicrobium         GGYNSGSVGRSSLPPPSQPSVA-Q-T---QAAPVQTQ-----V-ASAPA-----L-----      115
                             :    :

Pseudomonas sp.       --IVPAADPITTGSNP-----------------------------PAAPQ----------      171
Agrobacterium sp.     QAAAPVADNLTTATVRSDKNGWHTDGASSVTLRPGESIATISNR-YGVPEKELLRVNGLK      219
Caulobacter sp.       -ASTLKADNVVTGTTAKPMSGWSTVNAPKVTLRPGETVSTLSKR-YGVPEKEILKANGGA      224
Rhizobiaceae          ----------------------VRTAGVQQLPAP--VNPGVSRQPLAAPP-----ADNID      163
Bartonella sp.        -------------------------------SQ--------PTQ-V--------------      103
Bacillus subtilis     ASQ----QVAMA-GSNMTN--AVASSANSAMVQPGETLYGVARR-LNVSPNDLMAANNIT      165
Daeguia caeni         ----------------ASN--PVNKA----VSRADGSANTTGTQ-LASAAT---------      135
Brucella abortus      ----------------MRN--QVDQAQDMAASRVNNTVNAAETR-VASA-----------      128
Ochrobactrum          ----------------MQN--QVGQARDMAANQ----VNGAETR-VASA-----------      143
Nitratireductor       AAA----TPAPV-GADEGGEGWTRAGGTQVTVREGETLYNLSRR-FGVPVKAIMKVNNMA      187
Phyllobacterium       -------APVAN-AAPSRSQQM---ASAEPVQARQAAPL-------GASSGTLKTPDGRE      150
Rhizobiaceae          -------AETSN-GTMAQQAASGNGAGTRVTVQPGDTVYGLARR-YGVPADTIMRANGMS      163
Mesorhizobium         -------APAVD-RSVAQPALVQ------PKVAQAEENV------LKVPAGKKPLPNNQQ      152
Aquamicrobium         -------DPSTT-GTVRQAQ---------PAPMPSDKPF------QSAGEETKRLAGTGA      152


Pseudomonas sp.       ---------------------DVAARAASE---PA----------ALPTGAPRPMPRPSD      197
Agrobacterium sp.     T--AASAQAGQSILIPKFGQVRNAAKAAAG---DI----------ALNRNGDEPNPLRGP      264
Caulobacter sp.       ------VAPGQSVIIPTFGTAQNSAKNAAG---TI----------DLQN--KAPTPAREP      263
Rhizobiaceae          RTVTGSI-QRQPSQVPTAV-------------PAQPVPN----ASAQLPG-NVPLPKKAP      204
Bartonella sp.        -----------------------ASAGQVLGTPPHNL--------GQMSSSSSS------      126
Bacillus subtilis     D--PNMLRAGQSLTVPGVKAAGGAMVAAATNSGAQTL--------GQLKSTGTQAVA---      212
Daeguia caeni         -------------------AAQGATAGAVNAAREKTL--------GQLPAGG-QEAPG--      165
Brucella abortus      ---------------------ATVTHNTVNGAKEKVL--------GQLPAT-GQGAPRPM      158
Ochrobactrum          ---------------------ATTTHNAVNGTKEKVL--------GQLPATPGQGAPRPT      174
Nitratireductor       S--ADDLSAGQKVVIPTYVYSRKAPISAPDANPEVMAAKSSRGSRYDVPADKVPVPSRSP      245
Phyllobacterium       AKMSAQAAP---------------------------------------------------      159
Rhizobiaceae          P--SDNLRS---------------------------------------------------      170
Mesorhizobium         P--LST------------------------------------------------------      156
Aquamicrobium         P--AATQ-P---------------------------------------------------      158


Pseudomonas sp.       EQKVAVLPSGPSSRDKQQARAA-DPAKLV--SGNSKPEGVTYTVKPGDSLARIAKETGTP      254
Agrobacterium sp.     DQKVAVLPSQSVARDKVSA----ENGKLTPPGGKPMPPAGGYKVQPGDSLAKIARENGVS      320
Caulobacter sp.       EQKLAVLPTP--ARDKAVA----EPAKLTPPGGKPV--GGTYVVKPGDTITKIARETGTP      315
Rhizobiaceae          SERVAVLPEPTRVSKD----------NQQASAQKPVTTGSVYQVVAGDTLSAIARKTGSS      254
Bartonella sp.        -----------------------------MPSQSASKKNGSYIVQSGDTLYSVSRKTGVS      157
Bacillus subtilis     --------------------DA-KQAATNKVNNAVASATGGYTVQSGDTLHAIAQRNGVT      251
Daeguia caeni         -KNLA-------------------------AMPKTSAAGGGYIVQAGDSLYSIARKHNVP      199
Brucella abortus      DNNIAGVPQAPAVNGKKSS-PT-NMASAGGAIATPPSVGGAYVVKSGDSLFSIAKKHNVP      216
Ochrobactrum          DNNIAVVPAVPSVNGKKSAAAT-DLASAGANTATPPAPKGGYTVQSGDSLFSIAQKHNVP      233
Nitratireductor       DRNVAILPQTPKPKQRVAAAETSDVTAQKSSATPSPAKAGLYTVVAGDTLYGIARQRGTT      305
Phyllobacterium       -SNGAAVLQAPQAKEK----P----ASAAAKNTAQASSGGSYTVQSGDTLHAISRKTGSN      210
Rhizobiaceae          -GSKILIPGASSEIATQTASI----VPTKAAETAKTVAAGTYKVQEGDSLSRIASRTGAS      225
Mesorhizobium         -DKVAVLPQQPKAKEGTTTAQ----LDASTGKSAGSAGAGGYKVVEGDTLNRIAGKLGVT      211
Aquamicrobium         -QQLAAVPQPAK----------------PAASANQAVAGGSYTVQQGDTLSAISRKTGVS      201
                                                               * *  **::  :: . .

Pseudomonas sp.       IDALKSANGLTTATIRVGQTLKLPAGAGVK-ADEV------------KTASIPAKADKAT      301
Agrobacterium sp.     VAALKAANGISTESIRVGQTLAMPGAS----TDAI------------KTASVPAKEAAKA      364
Caulobacter sp.       IDQLKAANNLTSGGVRIGQTLKVANGAAAPAADTV------------KTASIPQKPVEKA      363
Rhizobiaceae          TAAIQQANGLDSAMIRVGQKLVIPGATVQANVAS----------------SVPAGVDPIV      298
Bartonella sp.        VESLKSANGLSNGAIRVGQSLIIPGGHNTEVASTAPQTKTQTPAA---SPETKQAVAPTK      214
Bacillus subtilis     AAALKQANGMSDGTIRVGQSLVIPASAAAAATQVAAVAKP---VQ----AAVDTTVK---      301
Daeguia caeni         VEQLKKANGLSDGAIRVGQSLIIPAATE-TSTQVAAVAPK---PE---KPAETSKVQ---      249
Brucella abortus      VDQLKAANGLTSGAIRVGQSLVIPSAAAGAPTQVAAITPQ---PA---NPAKAAS-----      265
Ochrobactrum          VDDLKKANGLSNGAIRVGQTLVIPAAGAAAVTQVAAVTPQ---PA---SPAKAVA-----      282
Nitratireductor       AQALKQANGLADGHLRIGQKLRIPAPGAVVVVAD-------------------EPVDPVM      346
Phyllobacterium       VEAIKQANNMTDGTVRIGQSLIIPPSNAALAQNVANNMKAKGSVDQVKTASTPLAEQPKV      270
Rhizobiaceae          VSSIKQANGLSDEAIRIGQTLKIPGAGGSVQVASVAP-------------ATPVKTDATS      272
Mesorhizobium         TAALKEANGLQDGRIRIGQTLKVPAATTAVAK------------------AAPAAVDPVV      253
Aquamicrobium         VASLQQANGLADGNIRIGQSLKIPGATGAPAATAVVAA----------AKPQPVNVDPVK      251
                         :: **.:    :*:**.* :

Pseudomonas sp.       --------PA-AYQPP--------KETVT-------------------EAASADSKESAP      325
Agrobacterium sp.     VETASA-KPE-PYKAP--------AAAATVP------SAPAATASVGDIEKKSDMASLAP      408
Caulobacter sp.       AAAAPK-PAA-AAAAP--------AQVAQVSVAPAAAKAAVDNASVSEVEKKSDVASAAP      413
Rhizobiaceae          TGGVTK-----------------PAGGYI---APKAQK--------TEIETMVERAAAAP      330
Bartonella sp.        TAAASQPAPSQPAAEPAKTAQNEPAKPAAEPAVAKSSD--------TTINQAENVAVVAP      266
Bacillus subtilis     ------TASTPPAAAK--QVPDGSVKPYT---PPQASN--------KVIEEAEQDVAMAP      342
Daeguia caeni         ------PVST----PP--NAATTEVKPYT---PPQASN--------KVIEEAEKDDTAAP      286
Brucella abortus      --------------AP--ANGGAEVKPYT---PPQASN--------KVIEDAEKDQAAAP      298
Ochrobactrum          --------------AA--PEAAGSVKPYT---PPQASN--------KVIEDAEKDQAAAP      315
Nitratireductor       TASTGGKRAA--------DATKSPVTAYT---PPEAANSARTSSDKAITDTVTKSAAIAP      395
Phyllobacterium       VASAAPQTAAPS--AAAAPQADPQAKPYT---PPQASE--------KVINDAEKDVAAAP      317
Rhizobiaceae          AATKTTAAPA-P--TPKQPEKSEQVAAYT---PPKKTE--------KV---IDEASETAP      315
Mesorhizobium         TSTPAPAKPA-V--AAAKPADAPTTASYT---PPKTE---------RLAQQAEQGAEAAP      298
Aquamicrobium         TASTPPPTQ---------QTASEKVASYT---PPKQGT--------KTVEQVDDDGAAAP      291
                                                                           .    **

Pseudomonas sp.       AATGIGKYRWPVTGAVVSRYGQNTEGKRNDGIDISVPAGTSVKAAENGVVIYAGNGLKEL      385
Agrobacterium sp.     ESTGIGKYRWPVRGAVINNFGDNVEGSRNDGINISVPEGTPIKAAENGVVIYAGNGLKQL      468
Caulobacter sp.       QSTGIGKYRWPVNGAVIAGYGQNVDGNRNDGIDISVPEGTPIKAAENGVVIYAGNGLKQL      473
Rhizobiaceae          DATGVGRLRWPVSGRVIAAYGSQSGGKHNDGIDIAVPEGTPVKAAENGVVIYAGDGLKDF      390
Bartonella sp.        QATGISKMRWPAQGRILSSFGQKEGSSTNDGIDIMAPEGSSVKAAENGVVIYAGDGLKEF      326
Bacillus subtilis     SATGISQMRWPVRGKVLTSFGQRDGGVVNDGIDIMVPEGTAVKAAENGVVIYAGDGLKEF      402
Daeguia caeni         SSTGIQQMRWPVRGRVLASFGQRDGGSVNDGIDIMVPEGTPVKAAENGVVIYAGDGLKEF      346
Brucella abortus      SSTGISQMRWPVRGRILASFGQREGTSVSDGIDIMVPEGTPVKAAENGVVIYAGDGLKEF      358
Ochrobactrum          SSTGISQMRWPVRGRILASFGQREGTAVSDGIDIMVPEGTSVKAAENGVVIYAGDGLKEF      375
Nitratireductor       EATGVERMRWPVRGRVIAGYGRKAGSKPNDGIDIAVPEGTPVKAAENGVVIYAGDGLKEF      455
Phyllobacterium       SATGVSGMRWPVRGRVVANYGKG-S----DGIDISVPEGTPIKAAENGVVIYSGDGLKEF      372
Rhizobiaceae          DATGIGRMRWPVRGRVISQFGKG-GGKASDGIDISVPEGTSVKAAENGVVIYAGDGLKEF      374
Mesorhizobium         NATGIDRMRWPVRGRVVSSYGKG-GGKANDGIDISVPEGTPVKAAENGVVIYAGDGLKEF      357
Aquamicrobium         NSTGIGKMRWPVKGRVISGYGQG-G----DGIDISVPKGTPVKAAENGVVIYAGDGLKEF      346
                       :**:   ***. * ::  :*        ***:* .* *: :**********:*:***::

Pseudomonas sp.       GNTVLVRHDDGTVTVYGHADNLAVQRGQKVQRGQQLATSGMSGSATRPMLHFEVRKDATP      445
Agrobacterium sp.     GNTVLVRHDDGKVTVYGNAANLDVQRGQKVQRGQTIATSGMTGSAKRPQVHFEVRKDATP      528
Caulobacter sp.       GNTVLVRHDDGKVTVYGHAGNISVTRGQKVTRGQTVASSGMSGDAKRPQVHFEVRKDATP      533
Rhizobiaceae          GNTVLVRHENGLVTVYGHNSKITVSRGTTVRRGQEIARSGLSGNADTPKLHFEVRKDSAP      450
Bartonella sp.        GNTVLIRHENNIVTVYGHNSKILVQRGQKVRRGDEIAKSGMSGNASTPRVHFEVRKNSSP      386
Bacillus subtilis     GQTVLVRHENGLVTVYGHNSKINVARGQKVRRGEEIARSGMSGNAKSPKLHFEVRKNSTP      462
Daeguia caeni         GQTVLIRHDNGLVTVYGHNSQILVQRGQKVRRGEEIAKSGMSGNAKSPKLHFEVRKNSTP      406
Brucella abortus      GQTVLIRHDNGLVTVYGHNSQIMVQRGQKVRRGEEIAKSGMSGNAKSPKLHFEVRKNSAP      418
Ochrobactrum          GQTVLIRHDNGLVTVYGHNSQILVQRGQKVRRGEDIAKSGMSGNAKSPKLHFEVRKNSSP      435
Nitratireductor       GNTVLVRHEDGLVTVYGHASQLTVARGDKVRRGQEIARSGMSGSADLPKLHFEVRKDSVP      515
Phyllobacterium       GNTVLVRHDNGLVTVYGNASKLNVQRGQKVKRGEELGKSGMTGNATSPKLHFEVRKNSTP      432
Rhizobiaceae          GNTVLVRHEDGLVTVYGHASSLKVQRGDKVKRGQEIAVSGMSGQTDAPKLHFEVRKNSAP      434
Mesorhizobium         GNTVLVRHENGLVTVYGHASEIKVQRGQKVKRGDEIALSGMSGATDQPKLHFEVRKNSTP      417
Aquamicrobium         GNTVLVRHDNGLVTVYGNASELSVKRGQTVKRGDQIALSGMSGNASAPKLHFEIRKNSAP      406
                      *:***:**::. *****:  .: * ** .* **: :. **::* :  * :***:**:: *

Pseudomonas sp.       VDPMTFLE- 453
Agrobacterium sp.     VNPSGFLE- 536
Caulobacter sp.       VNPITFLE- 541
Rhizobiaceae          VDPATYLE- 458
Bartonella sp.        VNPIKYLEN 395
Bacillus subtilis     VNPSKYLET 471
Daeguia caeni         VNPSKYLES 415
Brucella abortus      VNPTKYLES 427
Ochrobactrum          VNPSKYLES 444
Nitratireductor       VNPTGYLE- 523
Phyllobacterium       VDPTKYLES 441
Rhizobiaceae          VDPSTYLE- 442
Mesorhizobiu          VDPSTYLE- 425
Aquamicrobium         VDPSTYLE- 414
                      *:*  :**
```

**Fig. S3 | Sequence alignment of *dipM* and homologues of comparable size.** Domains are labelled in *B. abortus*: lipoprotein signal (red), LysM domain (blue) and M23 peptidase / dLytM domain (orange). The two described domains LysM and dLytM are highly conserved. Focusing on the N-terminal region (1-67), two residues are conserved in the various homologues, R35 and F36 (Fig. 1C). The *(asterisk) indicates positions which have a fully conserved residue. The : (colon) indicates conservation between groups of strongly similar properties, roughly equivalent to scoring > 0.5 in the Gonnet PAM 250 matrix. The . (period) indicates conservation between groups of weakly similar properties, roughly equivalent to scoring =< 0.5 and > 0 in the Gonnet PAM 250 matrix.

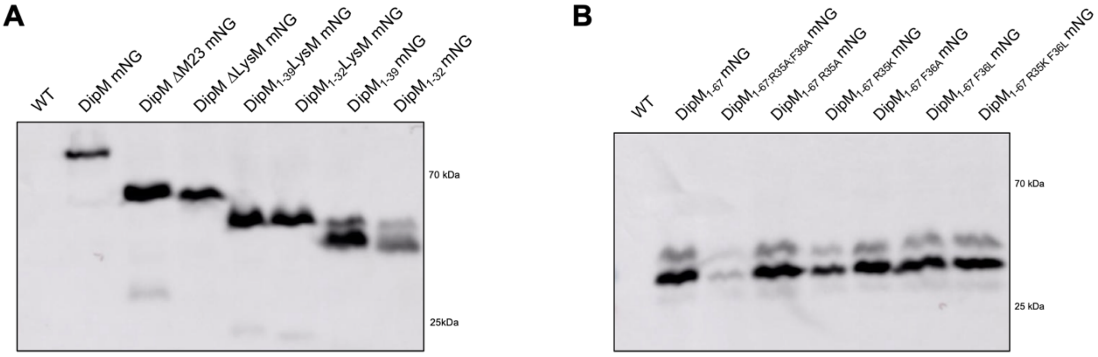


**Fig. S4 | DipM-truncated-versions fusion to the mNG present their expected size.** The various constructions of truncated DipM fused to the mNG were tested by Western blot with an anti-mNG antibody to determine stability of the fusions. (A) The WT control holds no mNG band. Expected molecular weights are as followed: DipM ± 73.6 kDa, DipM ΔM23 ± 52.2 kDa, DipM ΔLysM ± 49.4 kDa, $DipM_{1-39}$LysM ± 35.8 kDa, $DipM_{1-32}$LysM ± 35.0 kDa, $DipM_{1-39}$ ± 30.9 kDa, $DipM_{1-32}$ ± 30.1 kDa, mNG ± 25.8 kDa. The expect size of mNG (with linker) is 29.8 kDa. (B) $DipM_{1-67}$ and derivatives hold a molecular weight of ± 31.0 kDa. The expect size of mNG alone is 26.8 kDa.

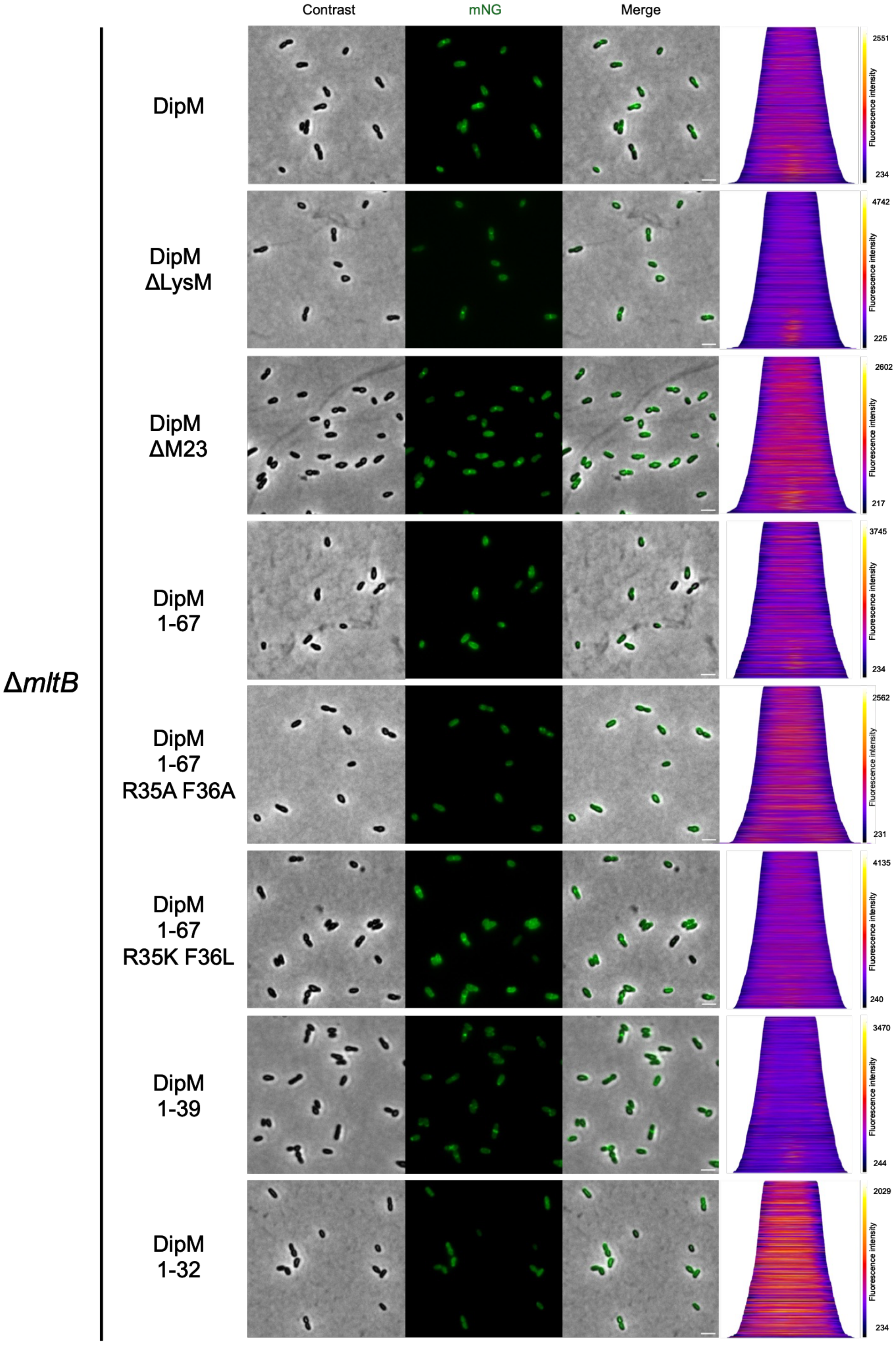


**Fig. S5 | DipM mid-cell localization in a *B. abortus* Δ*mltB* strain is attenuated compared to localization in a WT background.** Localization of truncated versions of *dipM* in the Δ*mltB* background was established by fluorescence microscopy. DipM truncations, fused on the C-terminal to a copy of mNG, were placed on pMR10 replicative plasmids. The full-length protein localizes at mid-cell of predivisional cells. Localization was maintained in a protein lacking the LysM domain (DipM ΔLysM), as well as a truncated version lacking any of the two predicted domains (DipM 1-67) but with poor resolution. Mutations or absence of the amino acids R35 and F36 lead to loss of mid-cell localization. The right panels show demographic representations of mNG localization. Cells are aligned based on their length (smallest on top). The graphs correspond to one representative experiment (number of bacteria: DipM n=1008, DipM ΔLysM n=1249, DipM ΔM23 n=753, DipM 1-67 n=614, DipM 1-67 $_{\text{R35A F36A}}$ n=1394, DipM 1-67 $_{\text{R35K F36L}}$ n=1430, DipM 1-39 n=938, DipM 1-32 n=497). Scale bar: 2 μm

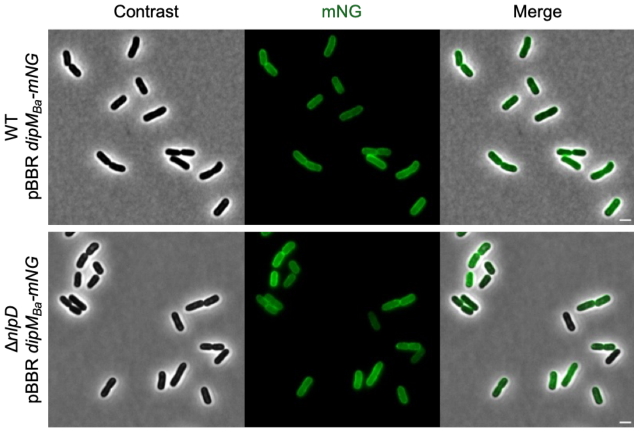


**Fig. S6 | DipM$_{Ba}$ localizes in the OM / periplasm in *E. coli,* without accumulating at the septum.** Localization of full-length *dipM* from *B. abortus* fused to a copy of the mNG was established by fluorescence microscopy in *E. coli* in a WT background and a Δ*nlpD* background. The strains presented a homogenous mNG signal around the cell enveloppe. Scale bar: 2 µm

```
E. coli            ------------------------------------------------------------ 0
B. abortus         MRLPILQHTSERLLRNVAIVLIAGFGAGCSADTMRFTDGIFTGST--SSQPVAQQPAGNV 58
Agrobacterium sp.  MRMRHSSKIGKSVAKMFAAALLASVATGCSSDATRFSGLFSSGPDRMTTASIPARQGGGA 60
Caulobacter sp.    MRMKSSPKFGKSVIKFAVAALLASAATGCSSDATRFSGLFSKS-DNITTASIPQRQGGGA 59


E. coli.           ------------------------------------------------------------ 0
B. abortus         YASAPVASA----------PPV------------------SSGTVQRNS---------LP 81
Agrobacterium sp.  YGQAPVPQGDMNGGYASAAPQ---GGYANQNMA-ANSYP-SSGGYGGGVQPSTARSASAS 115
Caulobacter sp.    YGRAPTPQADLGSGQAQALPPIPRNDYGSRNTAMAQPYPGNSGGYTS---PA-RTASAPV 115


E. coli.           ------------------------------------------------------------ 0
B. abortus         PVSSAPLGAPVAAA----STQM------RN-----QVDQAQDMAAS------------RV 114
Agrobacterium sp.  PVQRSELSAPP--------AVASRDPSTRNEAMAQPFPSAQRPAAPSLAAPAQQAAAPVA 167
Caulobacter sp.    AVQRSELAAPTGAGVQRNAAPMARDPATRQEALAQPFPGRQQAANTLVAPS---ASTLKA 172


E. coli.           ---------------MSAGSPKFTVRRIAALSLVSLWLAGCSDTSNPPAPVSSVNGNAPA 45
B. abortus         NNTV--------------NAAETRVASAATV-THNTV------NGAKEKVLGQ------- 146
Agrobacterium sp.  DNLTTATVRSDKNGWHTDGASSVTLRPGESIATISNR------YGVPEKELLRVNGLKTA 221
Caulobacter sp.    DNVVTGTTAKPMSGWSTVNAPKVTLRPGETVSTLSKR------YGVPEKEILKANGGA-- 224
                                     .: .  :    ::   .         .     :

E. coli.           N-TNSGMLITPPPKMGTTSTAQQPQIQPV--------QQPQIQATQQPQIQPVQPVAQQP 96
B. abortus         -----------LPATGQ------------------GAPRPM---DNNIAGVPQAPAVNGK 174
Agrobacterium sp.  ASAQAGQSI-LIPKFGQVRNAAKAAAGDIALNRNGDEPNPLRGPDQKVAVLPSQSVARDK 280
Caulobacter sp.    --VAPGQSV-IIPTFGTAQNSAKNAAGTIDLQN--KAPTPAREPEQKLAVLPTP--ARDK 277
                               *  *                       *     ::    *    ..

E. coli.           VQMENGRIVYNRQYGNIPKGSYSGSTYTVKKGDTLFYIAWITGNDFRDLAQRNNIQAPYA 156
B. abortus         K-SSPTNMA--SAGGAIATPPSVGGAYVVKSGDSLFSIAKKHNVPVDQLKAANGLTS-GA 230
Agrobacterium sp.  VSAENGKLT--PPGG---KPMPPAGGYKVQPGDSLAKIARENGVSVAALKAANGIST-ES 334
Caulobacter sp.    AVAEPAKLT--PPGG---KPV--GGTYVVKPGDTITKIARETGTPIDQLKAANNLTS-GG 329
                      .  .:.     *   .    .. * *: **::  **   .  .  *   *.: :  .

E. coli.           LNVGQTLQVGNASGTPITGGNAITQADAAEQGVVIKPAQNSTVAVASQPTITYSESSGEQ 216
B. abortus         IRVGQSLVIPSAAAGAPTQVAAITPQPANPAKAASAPANG------GAEVKPYTPP---- 280
Agrobacterium sp.  IRVGQTLAMPGAS----TDAIKTASVPAKEAAKAVETA--------SAKPEPYKAPAAA- 381
Caulobacter sp.    VRIGQTLKVANGAAAPAADTVKTASIPQKPVEKAAAAA--------PKPAAAAAAPAQV- 380
                   :.:**:* : ..:    :     :         .   *

E. coli.           SANKMLPNNKPTATTVTAPVTVPTASTTEPTVSSTSTSTPISTWRWPTEGKVIETFGASE 276
B. abortus         ------------------QASNKVIEDAEKDQAAAPSSTGISQMRWPVRGRILASFGQRE 322
Agrobacterium sp.  ---ATVP------SAPAATASVGDIEKKSDMASLAPESTGIGKYRWPVRGAVINNFGDNV 432
Caulobacter sp.    ---AQVSVAPAAAKAAVDNASVSEVEKKSDVASAAPQSTGIGKYRWPVNGAVIAGYGQNV 437
                                      .:    .  .   : :  ** *.  ***..* ::  :*

E. coli.           GGN--KGIDIAGSKGQAIIATADGRVVYAGNALRGYGNLIIIKHNDDYLSAYAHNDTMLV 334
B. abortus         GTSVSDGIDIMVPEGTPVKAAENGVVIYAGDGLKEFGQTVLIRHDNGLVTVYGHNSQIMV 382
Agrobacterium sp.  EGSRNDGINISVPEGTPIKAAENGVVIYAGNGLKQLGNTVLVRHDDGKVTVYGNAANLDV 492
Caulobacter sp.    DGNRNDGIDISVPEGTPIKAAENGVVIYAGNGLKQLGNTVLVRHDDGKVTVYGHAGNISV 497
                     .  .**:*   :*  : *: :* *:***:.*:  *: ::::*::. ::.*.:   : *

E. coli.           REQQEVKAGQKIATMGSTGTS-STRLHFEIRYKGKSVNPLRYLPQR       379
B. abortus         QRGQKVRRGEEIAKSGMSGNAKSPKLHFEVRKNSAPVNPTKYLES-       427
Agrobacterium sp.  QRGQKVQRGQTIATSGMTGSAKRPQVHFEVRKDATPVNPSGFLE--       536
Caulobacter sp.    TRGQKVTRGQTVASSGMSGDAKRPQVHFEVRKDATPVNPITFLE--       541
                    . *:*  *: :*. * :* :   ::***:* ..  ***  :*
```

**Fig. S7 | Sequence alignment of *dipM* and homologues in *Agrobacterium* sp.*, Caulobacter* sp. and *Escherichia coli.*** Domains are labelled in *B. abortus*: lipoprotein signal (red), LysM domain (blue) and M23 peptidase / dLytM domain (orange). The two described domains LysM and dLytM are highly conserved. Focusing on the N-terminal region (1-67), the two residues R35 and F36 (green) are conserved in the various homologues in the alphaproteobacteria *Agrobacterium* sp. and *Caulobacter* sp. However in *E. coli,* the two residues are not conserved in the *dipM* homologue *nlpD*. The *(asterisk) indicates positions which have a fully conserved residue. The : (colon) indicates conservation between groups of strongly similar properties, roughly equivalent to scoring > 0.5 in the Gonnet PAM 250 matrix. The . (period) indicates conservation between groups of weakly similar properties, roughly equivalent to scoring =< 0.5 and > 0 in the Gonnet PAM 250 matrix.

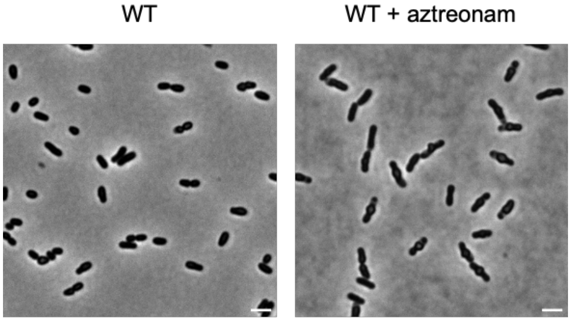


**Fig. S8 | Effect of Aztreonam treatment on *B. abortus* morphology.** Phase contrast microscopy shows morphological defect of *B. abortus* observed after 3 h of treatment with Aztreonam (200 µg/ml). Scale bar: 2 µm.

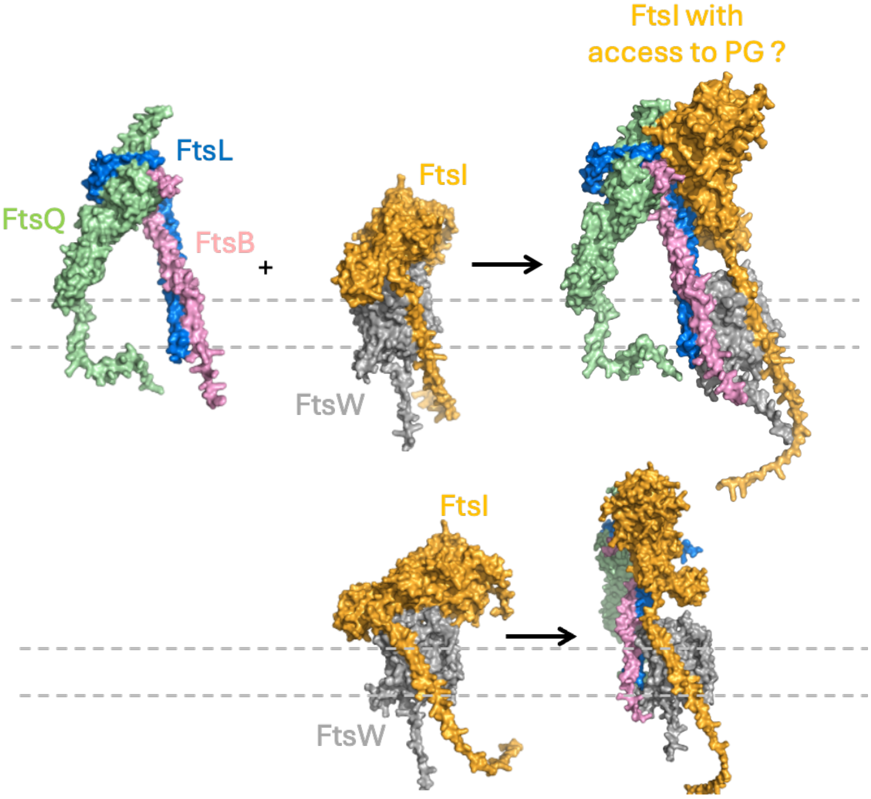


**Fig. S9 | Modeling of FtsQLB and FtsWI complexes of *B. abortus*.** FtsQLB and FtsWI AF predictions. Association of FstQLB with FtsIW is predicted to move the catalytic domain of the FtsI D,D-transpeptidase, perhaps to allow access to the PG sites of synthesis.

**Table S1 | DipM might interact with actors of the divisome complex, such as the FtsQLB complex and autolysins.** Pulldown assay and Mass Spectrometry was performed on DipM-mNG and compared to the WT. Read amounts of three replicates was used to determine the mean (column dipM and WT), before calculating the DipM/WT ratio. This table holds the candidates with the highest ratios, independent of the redicted compartiment localization. *As protein has not been annotaed in *B. abortus,* accession number in *B. melitensis* was employed.

| Identified Proteins (1978) | Accession Number | Alternate ID | Localization | Molecular Weight | DipM | WT | (DipM+1)/(wt+1) | $\log_2$(DipM+1)-log(WT+1) |
|---|---|---|---|---|---|---|---|---|
| **mNeonGreen** | QKaty23 | | | 27 kDa | 566,00 | 0,67 | 340,20 | 8,41 |
| Septum formation initiator | Q2YPV2 | **FtsB** | periplasmic / cytoplasmic membrane | 13 kDa | 18,00 | 0,00 | 19,00 | 4,25 |
| Peptidoglycan-binding LysM:Peptidase M23/M37 | Q2YNM3 | **DipM** | lipoprotein | 44 kDa | 839,33 | 53,67 | 15,37 | 3,94 |
| Secretion protein HlyD | Q2YRG6 | HlyD | periplasmic / cytoplasmic membrane | 44 kDa | 24,33 | 0,67 | 15,20 | 3,93 |
| Soluble lytic murein transglycosylase (Slt) | Q8YG59* | **SdpA** | periplasmic / cytoplasmic membrane | 75 kDa | 12,67 | 0,00 | 13,67 | 3,77 |
| Bifunctional glutamine synthetase adenylyltransferase/adenylyl-removing enzyme | Q2YMX3 | | cytoplasmic | 110 kDa | 12,00 | 0,00 | 13,00 | 3,70 |
| Cell division protein FtsQ | Q2YLY9 | **FtsQ** | periplasmic / cytoplasmic membrane | 32 kDa | 45,33 | 3,00 | 11,58 | 3,53 |
| Cell division ATP-binding protein FtsE | Q2YR72 | FtsE | periplasmic / cytoplasmic membrane | 25 kDa | 21,33 | 1,33 | 9,57 | 3,26 |
| Bacterial regulatory proteins, AsnC family | Q2YNK6 | | cytoplasmic | 18 kDa | 14,00 | 0,67 | 9,00 | 3,17 |
| Glycosyl transferase, family 25 | Q2YPI9 | | cytoplasmic | 27 kDa | 13,67 | 0,67 | 8,80 | 3,14 |
| Smr protein/MutS2 C-terminal | Q2YQZ7 | | cytoplasmic | 22 kDa | 7,67 | 0,00 | 8,67 | 3,12 |
| Generic methyltransferase | Q2YR82 | | cytoplasmic | 29 kDa | 15,67 | 1,00 | 8,33 | 3,06 |
| GTP pyrophosphokinase rsh | Q2YN11 | | cytoplasmic | 84 kDa | 23,00 | 2,00 | 8,00 | 3,00 |
| NAD binding site:Flavoprotein monooxygenase:Adrenodoxin reductase:Aromatic-ring hydroxylase | Q2YN81 | | cytoplasmic | 44 kDa | 20,33 | 1,67 | 8,00 | 3,00 |
| Alpha/beta hydrolase fold:Esterase/lipase/thioesterase, active site | Q2YIF4 | | cytoplasmic membrane | 37 kDa | 6,67 | 0,00 | 7,67 | 2,94 |
| **D-alanyl-D-alanine carboxypeptidase 1**, S11 family | Q2YR35 | | periplasmic / cytoplasmic membrane | 40 kDa | 6,33 | 0,00 | 7,33 | 2,87 |
| Cell division protein FtsL | Q2YM64 | **FtsL** | periplasmic / cytoplasmic membrane | 15 kDa | 18,33 | 1,67 | 7,25 | 2,86 |
| ABC transporter - ydda homolog? | Q2YRN0 | | cytoplasmic membrane | 69 kDa | 26,00 | 3,00 | 6,75 | 2,75 |
| Signal peptide protein - lalB homolog? | Q2YNV2 | | periplasmic | 18 kDa | 32,67 | 4,00 | 6,73 | 2,75 |
| TrkA-N:Potassium efflux system protein:TrkA potassium uptake protein:Sodium/hydrogen exchanger | Q2YJ27 | | cytoplasmic membrane | 68 kDa | 10,00 | 0,67 | 6,60 | 2,72 |
| tRNA-cytidine(32) 2-sulfurtransferase | Q2YNH1 | | cytoplasmic | 33 kDa | 11,67 | 1,00 | 6,33 | 2,66 |
| Transcriptional regulatory protein | Q2YRU4 | | cytoplasmic membrane | 22 kDa | 5,33 | 0,00 | 6,33 | 2,66 |
| Pollen allergen Poa pIX/Phl pVI, C-terminal | Q2YR38 | | lipoprotein | 44 kDa | 5,33 | 0,00 | 6,33 | 2,66 |
| TIGR02302 family protein | Q2YR84 | | cytoplasmic membrane | 98 kDa | 21,67 | 2,67 | 6,18 | 2,63 |
| Uroporphyrin-III C/tetrapyrrole (Corrin/Porphyrin) methyltransferase:Cobalamin (Vitamin B12) biosynthesis CbiG protein:Precor | Q2YQM3 | | cytoplasmic | 62 kDa | 21,33 | 2,67 | 6,09 | 2,61 |
| Isoprenylcysteine carboxyl methyltransferase | Q2YJU5 | | cytoplasmic membrane | 22 kDa | 5,00 | 0,00 | 6,00 | 2,58 |
| Bacterial regulatory protein LacI, HTH motif:Periplasmic binding protein/LacI transcriptional regulator | Q2YP65 | | cytoplasmic | 37 kDa | 5,00 | 0,00 | 6,00 | 2,58 |
| Urease accessory protein UreF 1 | Q2YPD3 | | cytoplasmic | 24 kDa | 5,00 | 0,00 | 6,00 | 2,58 |
| DUF922 domain-containing protein | Q2YQ44 | | periplasmic | 24 kDa | 5,00 | 0,00 | 6,00 | 2,58 |
| mannose-1-phosphate guanylyltransferase | Q2YMQ9 | | cytoplasmic | 52 kDa | 20,67 | 2,67 | 5,91 | 2,56 |
| ABC3 transporter permease protein domain-containing protein | Q2YNU6 | | cytoplasmic membrane | 89 kDa | 8,67 | 0,67 | 5,80 | 2,54 |
| ATP/GTP-binding site motif A (P-loop):ABC transporter:AAA ATPase | Q2YPM0 | | cytoplasmic membrane | 60 kDa | 25,67 | 3,67 | 5,71 | 2,51 |
| Anhydro-N-acetylmuramic acid kinase | Q2YNQ9 | | cytoplasmic | 40 kDa | 16,00 | 2,00 | 5,67 | 2,50 |
| HTH-type quorum sensing-dependent transcriptional regulator VjbR | Q2YJ50 | | cytoplasmic | 29 kDa | 4,67 | 0,00 | 5,67 | 2,50 |
| Esterase/lipase/thioesterase, active site:Prolyl aminopeptidase S33 | Q2YM48 | | cytoplasmic | 35 kDa | 4,67 | 0,00 | 5,67 | 2,50 |
| ABC transporter, transmembrane region:ATP/GTP-binding site motif A (P-loop):ABC transporter:AAA ATPase | Q2YKD2 | | cytoplasmic membrane | 58 kDa | 4,67 | 0,00 | 5,67 | 2,50 |
| Aldehyde dehydrogenase | Q2YJN0 | | cytoplasmic | 52 kDa | 4,67 | 0,00 | 5,67 | 2,50 |
| Probable GTP-binding protein EngB | Q2YJR1 | | cytoplasmic | 26 kDa | 10,33 | 1,00 | 5,67 | 2,50 |
| Transporter, putative HylD fusion domain | Q2YPC9 | | cytoplasmic membrane | 41 kDa | 14,00 | 1,67 | 5,63 | 2,49 |
| Esterase/lipase/thioesterase, active site | Q2YPI3 | | lipoprotein | 45 kDa | 21,00 | 3,00 | 5,50 | 2,46 |
| ATP/GTP-binding site motif A (P-loop):ABC transporter:AAA ATPase | Q2YP14 | | cytoplasmic | 30 kDa | 26,33 | 4,00 | 5,47 | 2,45 |
| phosphoenolpyruvate--protein phosphotransferase | Q2YLN7 | | cytoplasmic | 83 kDa | 55,00 | 9,33 | 5,42 | 2,44 |
| AsmA | Q2YRB2 | | periplasmic / cytoplasmic membrane | 69 kDa | 22,33 | 3,33 | 5,38 | 2,43 |
| Binding-protein-dependent transport systems inner membrane component | Q2YK05 | | cytoplasmic membrane | 44 kDa | 4,33 | 0,00 | 5,33 | 2,42 |
| DUF4105 domain-containing protein | Q2YJR6 | | cytoplasmic membrane | 41 kDa | 4,33 | 0,00 | 5,33 | 2,42 |
| Metallo-phosphoesterase | Q2YRS2 | | cytoplasmic | 33 kDa | 4,33 | 0,00 | 5,33 | 2,42 |
| ErfK/YbiS/YcfS/YnhG | Q2YNZ6 | | lipoprotein | 23 kDa | 4,33 | 0,00 | 5,33 | 2,42 |
| Sugar fermentation stimulation protein homolog | Q2YRG1 | | cytoplasmic | 26 kDa | 4,33 | 0,00 | 5,33 | 2,42 |
| Methyltransferase type 11 domain-containing protein | Q2YLN0 | | cytoplasmic | 32 kDa | 4,33 | 0,00 | 5,33 | 2,42 |
| Na(+)/H(+) antiporter NhaA | Q2YMB3 | | cytoplasmic membrane | 79 kDa | 41,67 | 7,00 | 5,33 | 2,42 |
| DNA 3'-5' helicase | Q2YQX2 | | cytoplasmic | 131 kDa | 9,67 | 1,00 | 5,33 | 2,42 |
| Biotin/lipoyl attachment:Biotin-requiring enzyme, attachment site:Carbamoyl-phosphate synthase L chain, ATP-binding:Carbamoyl | Q2YPN9 | | cytoplasmic | 72 kDa | 16,67 | 2,33 | 5,30 | 2,41 |
| peptidoglycan glycosyltransferase | Q2YNY5 | **Pbp1-like** | periplasmic / cytoplasmic membrane | 83 kDa | 34,33 | 5,67 | 5,30 | 2,41 |
| Senescence marker protein-30 (SMP-30) | Q2YQU7 | | cytoplasmic | 44 kDa | 9,00 | 1,00 | 5,00 | 2,32 |
| Histidine kinase | Q2YMV0 | | cytoplasmic membrane | 47 kDa | 4,00 | 0,00 | 5,00 | 2,32 |
| Phospho-N-acetylmuramoyl-pentapeptide-transferase | Q2YM68 | | cytoplasmic membrane | 39 kDa | 4,00 | 0,00 | 5,00 | 2,32 |
| Amidohydrolase | Q2YNH9 | | cytoplasmic | 41 kDa | 4,00 | 0,00 | 5,00 | 2,32 |
| Histidine kinase | Q2YMU1 | | cytoplasmic membrane | 65 kDa | 4,00 | 0,00 | 5,00 | 2,32 |
| Exodeoxyribonuclease 7 large subunit | Q2YL15 | | cytoplasmic | 56 kDa | 15,67 | 2,33 | 5,00 | 2,32 |
| Acriflavin resistance protein | Q2YPC8 | | cytoplasmic membrane | 111 kDa | 27,00 | 4,67 | 4,94 | 2,30 |
| Trk system potassium uptake protein TrkA | Q2YPW7 | | cytoplasmic membrane | 51 kDa | 13,67 | 2,00 | 4,89 | 2,29 |
| Beta-lactamase, class A:Penicillin-binding protein, transpeptidase domain:ATP/GTP-binding site motif A (P-loop):Penicillin-bi | Q2YM65 | FtsI | periplasmic / cytoplasmic membrane | 66 kDa | 23,00 | 4,00 | 4,80 | 2,26 |
| Myosin-14 | Q2YQA7 | | cytoplasmic | 35 kDa | 26,00 | 4,67 | 4,76 | 2,25 |
| Mechanosensitive (MS) ion channel | Q2YQ31 | | cytoplasmic membrane | 46 kDa | 11,67 | 1,67 | 4,75 | 2,25 |
| Ribosomal RNA large subunit methyltransferase H | Q2YLJ0 | | cytoplasmic | 18 kDa | 10,00 | 1,33 | 4,71 | 2,24 |
| DNA repair protein RadA | Q2YMH5 | | cytoplasmic | 49 kDa | 10,00 | 1,33 | 4,71 | 2,24 |
| Chitooligosaccharide deacetylase | Q2YPJ0 | | cytoplasmic | 26 kDa | 21,00 | 3,67 | 4,71 | 2,24 |
| NifH/frxC family:ATPase, ParA type | Q2YJA3 | | cytoplasmic | 45 kDa | 25,67 | 4,67 | 4,71 | 2,23 |
| AMP nucleosidase | Q2YMW4 | | cytoplasmic | 56 kDa | 24,00 | 4,33 | 4,69 | 2,23 |
| Protein HflC | Q2YS25 | | cytoplasmic membrane | 34 kDa | 52,00 | 10,33 | 4,68 | 2,23 |
| Histidine kinase | Q2YP02 | | cytoplasmic membrane | 47 kDa | 3,67 | 0,00 | 4,67 | 2,22 |
| Protoporphyrinogen IX oxidase | Q2YR08 | | cytoplasmic membrane | 20 kDa | 3,67 | 0,00 | 4,67 | 2,22 |
| ABC transporter:AAA ATPase | Q2YL82 | | cytoplasmic membrane | 26 kDa | 3,67 | 0,00 | 4,67 | 2,22 |
| SAM (And some other nucleotide) binding motif:Uroporphyrin-III C/tetrapyrrole (Corrin/Porphyrin) methyltransferase:Precorrin | Q2YRF7 | | cytoplasmic | 43 kDa | 3,67 | 0,00 | 4,67 | 2,22 |
| RNA-binding region RNP-1 (RNA recognition motif):Nickel-dependent hydrogenase b-type cytochrome subunit | Q2YJ32 | | cytoplasmic membrane | 21 kDa | 3,67 | 0,00 | 4,67 | 2,22 |
| Bacteroid development protein BacA | Q2YMA1 | | cytoplasmic membrane | 47 kDa | 8,33 | 1,00 | 4,67 | 2,22 |
| Bacterial regulatory protein, GntR family:Aminotransferase, class I and II | Q2YLQ8 | | cytoplasmic | 54 kDa | 6,67 | 0,67 | 4,60 | 2,20 |
| tRNA/rRNA methyltransferase | Q2YP21 | | cytoplasmic | 32 kDa | 17,33 | 3,00 | 4,58 | 2,20 |
| N-acetylmuramoyl-L-alanine amidase | Q2YNN6 | **AmiC** | periplasmic | 47 kDa | 23,33 | 4,33 | 4,56 | 2,19 |
| RNA-binding region RNP-1 (RNA recognition motif):Blue (Type 1) copper domain | Q2YS03 | | cytoplasmic membrane | 102 kDa | 21,67 | 4,00 | 4,53 | 2,18 |
| DNA polymerase III subunit alpha | Q2YNH5 | | cytoplasmic | 129 kDa | 8,00 | 1,00 | 4,50 | 2,17 |
| Glutelin:NADH-Ubiquinone oxidoreductase (Complex I), chain 5/L, N-terminal:NADH/Ubiquinone/plastoquinone (Complex I):NADH-ubi | Q2YKC4 | | cytoplasmic membrane | 106 kDa | 8,00 | 1,00 | 4,50 | 2,17 |
| 3-deoxy-D-manno-octulosonic acid transferase | Q2YIH5 | | cytoplasmic | 49 kDa | 9,33 | 1,33 | 4,43 | 2,15 |
| Cell wall polymerase | Q2YM70 | FtsW | periplasmic / cytoplasmic membrane | 42 kDa | 9,33 | 1,33 | 4,43 | 2,15 |
| Outer membrane efflux protein | Q2YNS2 | TolC | outermembrane / periplasmic | 48 kDa | 12,67 | 3,67 | 2,93 | 1,55 |
| D-alanyl-D-alanine carboxypeptidase 1, S11 family | Q2YRJ2 | BAB1_1193 | periplasmic / cytoplasmic membrane | 50 kDa | 4,33 | 2,33 | 1,60 | 0,68 |

### Table S2 | List of strains used in this study

| Name | Relevant characteristics | Reference |
| --- | --- | --- |
| *Brucella abortus* 544 strains | | |
| WT (Wild-type) | $Nal^R$ | (J.-M.Verger, INRA, Tours) |
| *dipM-mNG* | | (Roba *et al.,* 2022) |
| *dipM-TwinStrepTag* | | This study |
| *ftsB-mNG* | | This study |
| pKSKJMP-*dipM* | $Kan^R$ | This study |
| pMR10-*dipM-mNG* | $Kan^R$ | This study |
| pMR10-*dipM-ΔLysM-mNG* | $Kan^R$ | This study |
| pMR10-*dipM-ΔM23-mNG* | $Kan^R$ | This study |
| pMR10-*dipM-1-67-mNG* | $Kan^R$ | This study |
| pMR10-*dipM-1-39-mNG* | $Kan^R$ | This study |
| pMR10-*dipM-1-32-mNG* | $Kan^R$ | This study |
| pMR10-*dipM-1-67-R35AF36A-mNG* | $Kan^R$ | This study |
| pMR10-*dipM-1-67-R35KF36L-mNG* | $Kan^R$ | This study |
| pMR10-*dipM-1-67-R35A-mNG* | $Kan^R$ | This study |
| pMR10-*dipM-1-67-R35K-mNG* | $Kan^R$ | This study |
| pMR10-*dipM-1-67-F36A-mNG* | $Kan^R$ | This study |
| pMR10-*dipM-1-67-F36L-mNG* | $Kan^R$ | This study |
| pMR10-*dipM-1-39-LysM-mNG* | $Kan^R$ | This study |
| pMR10-*dipM-1-32-LysM-mNG* | $Kan^R$ | This study |
| Δ*mltB* | | This study |
| Δ*mltB* pMR10-*dipM-mNG* | $Kan^R$ | This study |
| Δ*mltB* pMR10-*dipM-ΔLysM-mNG* | $Kan^R$ | This study |
| Δ*mltB* pMR10-*dipM-ΔM23-mNG* | $Kan^R$ | This study |
| Δ*mltB* pMR10-*dipM-1-67-mNG* | $Kan^R$ | This study |
| Δ*mltB* pMR10-*dipM-1-39-mNG* | $Kan^R$ | This study |
| Δ*mltB* pMR10-*dipM-1-32-mNG* | $Kan^R$ | This study |
| Δ*mltB* pMR10-*dipM-1-67-R35AF36A-mNG* | $Kan^R$ | This study |
| Δ*mltB* pMR10-*dipM-1-67-R35KF36L-mNG* | $Kan^R$ | This study |
| *Agrobacterium tumefaciens C58* strains | | |
| WT (Wild-type) | | From R. Hallez lab |
| pMR10-*dipM-mNG* | $Kan^R$ | This study |
| pMR10-*dipM-ΔLysM-mNG* | $Kan^R$ | This study |
| pMR10-*dipM-ΔM23-mNG* | $Kan^R$ | This study |
| pMR10-*dipM-1-67-mNG* | $Kan^R$ | This study |
| pMR10-*dipM-1-39-mNG* | $Kan^R$ | This study |
| pMR10-*dipM-1-32-mNG* | $Kan^R$ | This study |
| pMR10-*dipM-1-67-R35AF36A-mNG* | $Kan^R$ | This study |
| pMR10-*dipM-1-67-R35KF36L-mNG* | $Kan^R$ | This study |
| *Caulobacter crescentus* CB15N strains | | |
| WT (Wild-type) | | From J-Y Matroule lab |
| pMR10-*dipM-mNG* | $Kan^R$ | This study |
| Δ*dipM* | | This study |
| Δ*dipM* pMR10 | $Kan^R$ | This study |

| | | |
|---|---|---|
| Δ*dipM* pMR10-*dipM-mNG* | $Kan^R$ | This study |
| Δ*dipM* pMR10-*dipM-C29A-mNG* | $Kan^R$ | This study |
| *Escherichia coli* K-12 strains | | |
| WT (Wild-type) | | (Moura et al., 2020) |
| pBBR-*dipM-mNG* | $Cm^R$ | This study |
| Δ*nlpD* | | (Baba *et al.,* 2006) |
| Δ*nlpD* pBBR-*dipM-mNG* | $Cm^R$ | This study |
| BTH101 | | (Moura et al., 2020) |
| BTH101 pSTM25-*dipM* pUTM18C-*dipM* | $Spect^R Amp^R$ | This study |
| BTH101 pSTM25-*dipM* pUTM18C-*amiC* | $Spect^R Amp^R$ | This study |
| BTH101 pSTM25-*dipM* pUTM18C-*mltB* | $Spect^R Amp^R$ | This study |
| BTH101 pSTM25-*dipM* pUTM18C-*ftsL* | $Spect^R Amp^R$ | This study |
| BTH101 pSTM25-*dipM* pUTM18C-*ftsQ* | $Spect^R Amp^R$ | This study |
| BTH101 pSTM25-*ftsB* pUTM18C-*dipM* | $Spect^R Amp^R$ | This study |
| BTH101 pSTM25-*ftsB* pUTM18C-*amiC* | $Spect^R Amp^R$ | This study |
| BTH101 pSTM25-*ftsB* pUTM18C-*mltB* | $Spect^R Amp^R$ | This study |
| BTH101 pSTM25-*ftsB* pUTM18C-*ftsL* | $Spect^R Amp^R$ | This study |
| BTH101 pSTM25-*ftsB* pUTM18C-*ftsQ* | $Spect^R Amp^R$ | This study |
| BTH101 pSTM25-*ftsL* pUTM18C-*dipM* | $Spect^R Amp^R$ | This study |
| BTH101 pSTM25-*ftsL* pUTM18C-*amiC* | $Spect^R Amp^R$ | This study |
| BTH101 pSTM25-*ftsL* pUTM18C-*mltB* | $Spect^R Amp^R$ | This study |
| BTH101 pSTM25-*ftsL* pUTM18C-*ftsL* | $Spect^R Amp^R$ | This study |
| BTH101 pSTM25-*ftsL* pUTM18C-*ftsQ* | $Spect^R Amp^R$ | This study |
| BTH101 pSTM25-*ftsQ* pUTM18C-*dipM* | $Spect^R Amp^R$ | This study |
| BTH101 pSTM25-*ftsQ* pUTM18C-*amiC* | $Spect^R Amp^R$ | This study |
| BTH101 pSTM25-*ftsQ* pUTM18C-*mltB* | $Spect^R Amp^R$ | This study |
| BTH101 pSTM25-*ftsQ* pUTM18C-*ftsL* | $Spect^R Amp^R$ | This study |
| BTH101 pSTM25-*ftsQ* pUTM18C-*ftsQ* | $Spect^R Amp^R$ | This study |
| BTH101 pSTM25-*amiC* pUTM18C-*dipM* | $Spect^R Amp^R$ | This study |
| BTH101 pSTM25-*amiC* pUTM18C-*amiC* | $Spect^R Amp^R$ | This study |
| BTH101 pSTM25-*amiC* pUTM18C-*mltB* | $Spect^R Amp^R$ | This study |
| BTH101 pSTM25-*amiC* pUTM18C-*ftsL* | $Spect^R Amp^R$ | This study |
| BTH101 pSTM25-*amiC* pUTM18C-*ftsQ* | $Spect^R Amp^R$ | This study |
| BTH101 pSTM25-*mltB* pUTM18C-*dipM* | $Spect^R Amp^R$ | This study |
| BTH101 pSTM25-*mltB* pUTM18C-*amiC* | $Spect^R Amp^R$ | This study |
| BTH101 pSTM25-*mltB* pUTM18C-*mltB* | $Spect^R Amp^R$ | This study |
| BTH101 pSTM25-*mltB* pUTM18C-*ftsL* | $Spect^R Amp^R$ | This study |
| BTH101 pSTM25-*mltB* pUTM18C-*ftsQ* | $Spect^R Amp^R$ | This study |
| BTH101 pSTM25-*lptC* pUTM18C-*lptA* | $Spect^R Amp^R$ | (Moura et al., 2020) |
| Other *Escherichia coli* strains | | |
| DH10B | F- endA1 recA1 galE15 galK16 nupG rpsL ΔlacX74 Φ80lacZΔM15 araD139 Δ(ara,leu)7697 mcrA Δ(mrr-hsdRMS- mcrBC)λ | Invitrogen |
| S17.1 | M294::RP4-2 (Tc::Mu)(Km::Tn7) | (Simon *et al.,* 1983) |

### Table S3 | List of plasmids used in this study

| Plasmid name | Reference |
| --- | --- |
| pNPTS138 | M. R. K. Alley, Imperial College of Science,London,UK |
| pMR10 | C.D. Mohr and R.C. Roberts, Stanford University, US |
| pBBR_MCS1 | (Kovach *et al*., 1994) |
| pKSKJMP | This study |
| pMR10-*dipM-mNG* | This study |
| pMR10-*dipM- ΔLysM-mNG* | This study |
| pMR10-*dipM- ΔM23-mNG* | This study |
| pMR10-*dipM-1-67-mNG* | This study |
| pMR10-*dipM-1-39-mNG* | This study |
| pMR10-*dipM-1-32-mNG* | This study |
| pMR10-*dipM-1-67-R35AF36A-mNG* | This study |
| pMR10-*dipM-1-67-R35KF36L-mNG* | This study |
| pMR10-*dipM-1-67-R35A-mNG* | This study |
| pMR10-*dipM-1-67-R35K-mNG* | This study |
| pMR10-*dipM-1-67-F36A-mNG* | This study |
| pMR10-*dipM-1-67-F36L-mNG* | This study |
| pMR10-*dipM-1-39-LysM-mNG* | This study |
| pMR10-*dipM-1-32-LysM-mNG* | This study |
| pMR10-*dipM-C29A-mNG* | This study |
| pNPTS138-*ftsB-mNG* | This study |
| pKSKJMP-sg*dipM* | This study |
| pNPTS138-*dipM-TwinStrepTag* | This study |
| pNPTS-Δ*mltB* | This study |
| pNPTS-Δ*dipMCc* | This study |
| pBBR_MCS1-*dipM-mNG* | This study |
| pJMP1339t2 | (Roba *et al*., 2022) |
| pJMP1039 | Initial CRISPRi plasmid (Addgene Plasmid #119239) |
| pSTM25 | (Moura *et al.,* 2020) |
| pUTM18C | (Moura *et al.,* 2020) |
| pSTM25-*dipM* | This study |
| pUTM18C-*dipM* | This study |
| pSTM25-*amiC* | This study |
| pUTM18C-*amiC* | This study |
| pSTM25-*ftsL* | This study |
| pUTM18C-*ftsL* | This study |
| pSTM25-*ftsB* | This study |
| pSTM25-*ftsQ* | This study |
| pUTM18C-*ftsQ* | This study |
| pSTM25-*mltB* | This study |
| pUTM18C-*mltB* | This study |
| pSTM25-*lptC* | (Moura *et al.,* 2020) |
| pUTM18C-*lptA* | (Moura *et al.,* 2020) |

**Table S4 | List of primers used in this study.** Nucleotides not annealing on DNA template are shown in **bold**, underlined characters represent point mutations and UPPERCASE corresponds to restriction site.

| Construction | Primer name | Primer sequence |
|---|---|---|
| pMR10-*dipM-mNG* | pMR10_dipMC_mNG_xba_for | **TCTAGA**tgagtttcgagtatggacgagttg |
| | R-end-907-linker-KpnI | **ccgCTCGAGcccGGTACC**ggtgattccagatatttggtcgg |
| | F-kpnI-linker-mNG | **cggGGTACCgggCTCGAGcggc**ggcggtggcgactac |
| | AV_mNG_ecoRI_rev | **GAATTC**ttacttatacagttcatccatgcccatga |
| pMR10-*dipM-ΔLysM-mNG* | pMR10_dipMC_mNG_xba_for | **TCTAGA**tgagtttcgagtatggacgagttg |
| | AV_noLysM_rev | **gcactggctgctttggc**ggccgaagccacggg |
| | AV_noLysM_for | **cccgtggcttcggcc**gccaaagcagccagtgc |
| | AV_dipM_noLysM_link_rev | **cggaacatgaatatgtggtatgtcggccg**ttgattccagatatttggtcggattgac |
| | AV_mNG_linker_for | acggccgacataccacatattcatgttccgtcgaagggcgaagaagacaac |
| | AV_mNG_ecoRI_rev | **GAATTC**ttacttatacagttcatccatgcccatga |
| pMR10-*dipM-ΔM23-mNG* | pMR10_dipMC_mNG_xba_for | **TCTAGA**tgagtttcgagtatggacgagttg |
| | AV_dipM_M23_rev | **cggaacatgaatatgtggtatgtcggccgt**cgggtttgccggctgc |
| | AV_mNG_linker_for | acggccgacataccacatattcatgttccgtcgaagggcgaagaagacaac |
| | AV_mNG_ecoRI_rev | **GAATTC**ttacttatacagttcatccatgcccatga |
| pMR10-*dipM-1-39-mNG* | pMR10_dipMC_mNG_xba_for | **TCTAGA**tgagtttcgagtatggacgagttg |
| | PP_rft_rev | **CTCGAGcccGGTACCgg**gccgtctgtgaagcgc |
| | AV_mNG_linker_for | acggccgacataccacatattcatgttccgtcgaagggcgaagaagacaac |
| | AV_mNG_ecoRI_rev | **GAATTC**ttacttatacagttcatccatgcccatga |
| pMR10-*dipM-1-32-mNG* | pMR10_dipMC_mNG_xba_for | **TCTAGA**tgagtttcgagtatggacgagttg |
| | PP_P3_rev | **gCTCGAGcccGGTACCgg**atcagcactgcacccg |
| | AV_mNG_linker_for | acggccgacataccacatattcatgttccgtcgaagggcgaagaagacaac |
| | AV_mNG_ecoRI_rev | **GAATTC**ttacttatacagttcatccatgcccatga |
| pMR10-*dipM-1-67-mNG* | pMR10_dipMC_mNG_xba_for | **TCTAGA**tgagtttcgagtatggacgagttg |
| | AM_dipM_am_rev | **cggaacatgaatatgtggtatgtcggccgt**ggccgaagccacggg |
| | AV_mNG_linker_for | acggccgacataccacatattcatgttccgtcgaagggcgaagaagacaac |
| | AV_mNG_ecoRI_rev | **GAATTC**ttacttatacagttcatccatgcccatga |
| pMR10-*dipM-1-67-R35AF36A-mNG* | dipm_RF_AA_rev | gtctgtgGCgGCcatcgtatcagcactgcac |
| | dipM_RF_AA_for | cgatgGCcGCcacagacggcatttttactgg |
| pMR10-*dipM-1-67-R35KF36L-mNG* | dipM_RF_KL_rev | ccagtaaaaatgccgtctgtCaaCTTcatcgtatcagcactgcacc |
| | dipM_RF_KL_for | AAGttGacagaccgcatttttactggttc |
| pMR10-*dipM-1-67-R35A-mNG* | dipM_R_A_rev | cagtaaaaatgccgtctgtgaagGCcatcgtatcagcactgcacc |
| | dipM_R_A_for | GCcttcacagaccgcatttttactg |
| pMR10-*dipM-1-67-R35K-mNG* | dipM_R_K_rev | ccagtaaaaatgccgtctgtgaaCTTcatcgtatcagcactgcacc |
| | dipM_R_K_for | AAGttcacagaccgcatttttactgg |
| pMR10-*dipM-1-67-F36A-mNG* | dipM_F_A_rev | ccagtaaaaatgccgtctgtgGCgcgcatcgtatcagcactg |
| | dipM_F_A_for | GCcacagacggcatttttactgg |
| pMR10-*dipM-1-67-F36L-mNG* | dipM_F_L_rev | gaaccagtaaaaatgccgtctgtCaagcgcatcgtatcagcac |
| | dipM_F_L_for | Gacagacggcatttttactggttc |
| pMR10-*dipM-1-39-LysM-mNG* | pMR10_dipMC_mNG_xba_for | **TCTAGA**tgagtttcgagtatggacgagttg |
| | LysM_rft_rev | **gctcttcacgacgtaggc**gccgtctgtgaagcgc |
| | LysM_rft_for | **gcgcttcacagacggc**gcctacgtcgtgaagagc |
| | LysMc_AV_rev | **CTCGAGcccGGTACCgg**cggaataacgagcgactgc |
| | Check_linker | GGTACCgggCTCGAGc |
| | AV_mNG_ecoRI_rev | **GAATTC**ttacttatacagttcatccatgcccatga |
| pMR10-*dipM-1-32-LysM-mNG* | pMR10_dipMC_mNG_xba_for | **TCTAGA**tgagtttcgagtatggacgagttg |
| | LysM_P3_r | **gctcttcacgacgtaggc**atcagcactgcacccgg |
| | LysM_P3_for | **ccgggtgcagtgctgat**gcctacgtcgtgaagagc |
| | LysMc_AV_rev | **CTCGAGcccGGTACCgg**cggaataacgagcgactgc |
| | Check_linker | GGTACCgggCTCGAGc |
| | AV_mNG_ecoRI_rev | **GAATTC**ttacttatacagttcatccatgcccatga |
| pMR10-*dipM-C29A-mNG* | pMR10_dipMC_mNG_xba_for | **TCTAGA**tgagtttcgagtatggacgagttg |
| | dipM_sol_rev | cgcatcgtatcagcactgGCcccggctccaaaaccgg |
| | dipM_sol_fwd | GCcagtgctgatacgatgcg |
| | R-end-907-linker-KpnI | **ccgCTCGAGcccGGTACC**ggtgattccagatatttggtcgg |
| | F-kpnI-linker-mNG | **cggGGTACCgggCTCGAGcggc**ggcggtggcgactac |
| | AV_mNG_ecoRI_rev | **GAATTC**ttacttatacagttcatccatgcccatga |
| pNPTS138-*ftsB-mNG* | AM_FtsB_Apa_for | **GGGCCC**tggggcagccggtcag |
| | AM_FtsB_rev | **cttcttcgcccttcgagaccat**ttcagcttccttcccggatattttac |
| | FtsB_mNG_for | **tatccgggaaggaagctgaaatg**gtctcgaagggcgaagaag |
| | FtsB_mNG_rev | **cggaatgaatatgtggtatgtcgaattcgt**cttatacagttcatccatgcccatg |
| | AV_FtsB_for | **acgaattcgacataccacatattcattccg**tggaccaagcagaaacgtaaatc |
| | AV_FtsB_Nhe_rev | **GCTAGC**ttaatttgatcgatcttccctggag |
| pKSKJMP-sg*dipM* | sg0907 CN FWD | **aaac**gaacgattgcgacattccgc |
| | sg0907 CN REV | **tagt**gcggaatgtcgcaatcgttc |

| | | |
|---|---|---|
| pNPTS138-*dipM-TwinStrepTag* | dipMstrep_am_for | **GGGCCC**tgcctacgtcgtgaagag |
| | dipMStrep_am_rev | **acccgagccgccaccgcccgagccaccgcc**tgattccagatatttggtcgga |
| | dipMStrep_for | **ggcggtggctcgggcggtggcggctcgggt**agcgcttggtcgcac |
| | dipMstrep_rev | **ctttttcattttttcctgctgaaactgcta**cttttcgaattggggatgagac |
| | dipMstrep_av_for | cagtttcagcaggaaaaaatgaaaaag |
| | dipMstrep_av_rev | GCTAGCtgaccagcttgtggacaatac |
| pNPTS-Δ*mltB* | DmltB-for1 | **ACTAGT**gtgctggacatggagtggaac |
| | DmltB-rev1 | **gacaacc**ggaaaacaactcacgctaagttgg |
| | DmltB-for2 | **ccaacttagcgtgagttgttttcc**ggttgtctcgcaggcgc |
| | DmltB-rev2 | **GAATTC**tctcgatcaatatgatcgcaaaggc |
| pNPTS-ΔdipMCc | DdipM_FWD1 | **ACTAGT**ctcttcaaggaccgctcgtg |
| | DdipM-REV1 | **cgaagcgggcccatcctga**agcgtctcctttcccgtc |
| | DdipM-FWD2 | **cgct**tcaggatgggcccgcttcg |
| | DdipM-REV2 | **GAATTC**caatccgggcgctgagc |
| pBBR_MCS1-*dipM-mNG* | pBBR-plac-for | agctgtttcctgtgtgaaattg |
| | pBBR-dipMmNG-for | **gcggataacaatttcacacaggaaacagct**atgcgtttaccaattttgcagc |
| | pBBR-dipMmNG-rev | **catcgcagtcggcctattggttaaaaaatg**ttacttatacagttcatccatgccc |
| | pBBR-plac-rev | cattttttaaccaataggccgactg |
| pSTM25-*dipM* / pUTM18C-*dipM* | F-BamHI-C-dipM-BACTHp | **catGGATCC**cagtgctgatacgatgcgcttc |
| | R-KpnI-stop-dipM-BACTHp | **gtGGTACC**ttatgattccagatatttggtcggattgacc |
| pSTM25-*amiC* / pUTM18C-*amiC* | F-BamHI-C-amiC-BACTHp | **catGGATCC**cgccgatagcccggctccg |
| | R-KpnI-Stop-amiC-BACTHp | **gtGGTACC**ctatccgccgctgagatttgagggtc |
| pSTM25-*ftsL* | F-PstI-GG-ftsL-BACTHp25 | **atCTGCAGg**gatcaagtatgaggctgaaaagcagatcgccgtga |
| | R-KpnI-stop-ftsL-BACTHp | **gtGGTACC**tcagccgcatggccagcgcctc |
| pUTM18C-*ftsL* | F-PstI-G-ftsL-BACTHp18 | **atCTGCAG**gatcaagtatgaggctgaaaagcagatcgccgtga |
| | R-KpnI-stop-ftsL-BACTHp | **gtGGTACC**tcagccgcatggccagcgcctc |
| pSTM25-*ftsB* | F-PstI-GG-ftsB-BACTHp25 | **atCTGCAGg**gtggaccaagcagaaacgtaaatc |
| | R-KpnI-stop-ftsB-BACTHp | **gtGGTACC**ttaatttgatcgatcttccctggag |
| pSTM25-*ftsQ* | F-PstI-GG-ftsQ-BACTHp25 | **atCTGCAGg**gtttgcgttgaacggaaaatcg |
| | R-KpnI-stop-ftsQ-BACTHp | **gtGGTACC**tcatacgcgattccccatacg |
| pUTM18C-*ftsQ* | F-PstI-G-ftsQ-BACTHp18 | **atCTGCAG**gtttgcgttgaacggaaaatcg |
| | R-KpnI-stop-ftsQ-BACTHp | **gtGGTACC**tcatacgcgattccccatacg |
| pSTM25-*mltB* / pUTM18C-*mltB* | BTH-mltB-Bam | **GGATCCc**gcgacaaccccggctc |
| | BTH-mltB-Kpn | **GGTACC**tcaaagcctgtcgagaagttcc |

#### Table S5 | Table of ORF investigated in this study

| Gene name | ORF number in *B. abortus* 2308 | Uniprot accession number |
|---|---|---|
| *dipM* | BAB1_0907 | Q2YMN3 |
| *amiC* | BAB1_0931 | Q2YNN6 |
| *ftsB* | BAB1_1153 | Q2YPV2 |
| *ftsL* | BAB1_1457 | Q2YM64 |
| *ftsQ* | BAB1_1446 | Q2YLY9 |
| *mltB* | BAB1_1466 | Q2YM37 |
